# Specific DNA Recognition Induces Folding Transition of the Oncogenic Fusion Protein PAX3::FOXO1

**DOI:** 10.64898/2026.12.20.775662

**Authors:** Debarati Mazumder, Devi Prasanna Behera, Rabindranath Paul, Barun Kumar Maity

## Abstract

Alveolar rhabdomyosarcoma (ARMS) is an aggressive paediatric cancer, predominantly driven by the oncogenic fusion transcription factors PAX3::FOXO1 and PAX7::FOXO1. Although PAX3::FOXO1 aberrantly activates PAX3 target genes, the molecular determinants governing its conformational behaviour and DNA-dependent regulation remain poorly understood. Here, we use microsecond-scale all-atom molecular dynamics (MD) simulations to characterize the conformational ensembles and interaction networks of PAX3::FOXO1 in its apo and DNA-bound states. Our results reveal that DNA binding does not substantially alter the global dimensions of PAX3::FOXO1 but increases solvent exposure and induces redistribution of intramolecular contacts and formation of new intermolecular interactions involving hydrogen bonds, salt bridges, and cation–π interactions. Rearrangements of these interactions are associated with the transition from random coil to beta-sheet at the DNA-binding domain (DBD) as well as α-helix to random coil in the transcription activating domain (TAD), which could be a potential structural element for recognition by transcriptional regulatory proteins. Additionally, DNA-binding significantly alters global dynamics, reshapes the conformational landscape, and residue-level interaction network of PAX3::FOXO1, which could provide testable hypotheses for targeting PAX3::FOXO1. This may facilitate structure-guided strategies for disrupting its oncogenic activity in ARMS.

**Table of Content:** 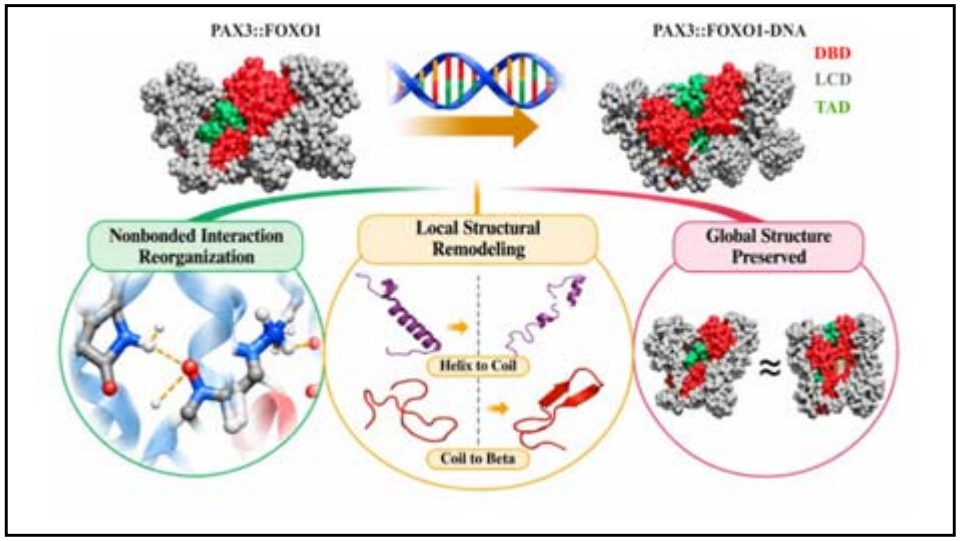

## 1. INTRODUCTION

Rhabdomyosarcoma (RMS) is the most common paediatric soft-tissue sarcoma and comprises two major histological subtypes: alveolar rhabdomyosarcoma (ARMS) and embryonal rhabdomyosarcoma (ERMS). ARMS is an aggressive subtype frequently associated with recurrent chromosomal translocations, most notably t(2;13)(q35;q14) and t(1;13)(p36;q14), which generate the oncogenic fusion transcription factors PAX3::FOXO1 and PAX7::FOXO1, respectively^1^. PAX3::FOXO1 is the predominant fusion protein, accounting for approximately 60% of fusion-positive ARMS cases, whereas PAX7::FOXO1 occurs in approximately 20%^2–4^. These fusion proteins reprogram transcription regulation by combining the DNA-binding properties of the PAX3/PAX7 moiety with the transcriptional regulatory functions of FOXO1, thereby establishing aberrant gene-expression programs that contribute to malignant transformation and tumour progression^5^. Among these fusion proteins, PAX3::FOXO1 has been extensively implicated in the aberrant activation of genes involved in myogenic differentiation, cell proliferation, survival, and tumour progression, including MYOD1, MYOG, FGFR4, MET, IGF2, and PDGFRA etc.^6,7^. Its high prevalence and central role in driving the malignant phenotype of fusion-positive ARMS (FP-ARMS) make PAX3::FOXO1 an attractive target for developing targeted therapeutic strategies. However, selectively targeting PAX3::FOXO1-mediated oncogenic transcription remains a major therapeutic challenge. Therefore, a detailed understanding of the molecular mechanisms underlying its transcriptional dysregulation is essential. In particular, elucidating how DNA binding influences the conformational landscape, intramolecular interaction networks, and structural re-organization of PAX3::FOXO1 may provide important insights into its aberrant transcriptional activity and reveal previously unrecognized opportunities for therapeutic intervention.

Transcription factors (TFs) typically contain one or more structured DNA-binding domains (DBDs) that mediate sequence-specific DNA recognition, alongside low-complexity domains (LCDs) that facilitate interactions with transcriptional cofactors and other regulatory proteins^8^. Through binding to promoter and enhancer elements, TFs recruit transcriptional machinery and associated cofactors to establish the spatiotemporal regulation of gene expression^9^. Beyond sequence-specific recognition, TF–DNA interactions can induce conformational rearrangements in both the transcription factor and DNA, thereby influencing protein stability, allosteric communication, cofactor recruitment, and transcriptional activity^10–12^. For example, DNA binding induces structural rearrangements in the DNA-binding loops of p53^13^, reorganizes the winged-helix DNA-binding domain of FOXO3^14^, and triggers a substantial conformational transition in STAT1 that stabilizes its active dimeric state and promotes transcriptional activation^15^. Such DNA-induced structural transitions may, therefore, represent an important mechanism through which TFs modulate their regulatory functions. We hypothesize that DNA binding similarly remodels the conformational landscape of PAX3::FOXO1, potentially influencing its aberrant transcriptional activity through changes in its structural organization, intramolecular interactions, and interactions with transcriptional cofactors.

PAX3::FOXO1 is a relatively large protein of approximately 100 kDa, comprising structured DBD (aa 1-276) and extensive low-complexity sequences (aa 277-836)^18^. Its size, conformational heterogeneity, and intrinsically disordered regions present substantial challenges for experimentally resolving its conformational landscape and DNA-induced structural transitions using high-resolution techniques such as nuclear magnetic resonance (NMR) spectroscopy and X-ray crystallography^16–18^. In particular, the coexistence of structured domains and flexible, disordered regions complicates the characterization of the dynamic interplay between DNA recognition and long-range intramolecular interactions. To address this challenge, we have performed all-atom, explicit-solvent molecular dynamics (MD) simulations of both free PAX3::FOXO1 and the PAX3::FOXO1–DNA complex, with three independent 1 μs trajectories for each system. Guided by the available structural and functional information on wild-type PAX3 and FOXO1, we delineated distinct structural and low-complexity regions of the fusion protein to systematically characterize and compare their interaction networks in the free and DNA-bound states. Our analyses reveal that DNA binding alters the folding and conformational landscape of PAX3::FOXO1. Specifically, DNA association reorganizes hydrogen-bond and salt-bridge networks, and cation–π interactions, and reshapes correlated motions. Collectively, these findings provide molecular-level insights into how DNA binding remodels the intramolecular interaction network and conformational dynamics of PAX3::FOXO1, offering a mechanistic framework for understanding how DNA engagement may contribute to its aberrant transcriptional function in ARMS.

## 2. METHODS

### 2.1. Molecular Modelling and Simulation Systems

All-atom molecular dynamics (MD) simulations were performed to investigate the conformational rearrangements of PAX3::FOXO1 upon sequence-specific DNA binding and to identify the key residues and non-covalent interactions governing its structural organization and dynamics. Although the atomic structure of the human PAX3 homeodomain (HD) in complex with DNA was experimentally elucidated (PDB ID: 3CMY)^19^, the counter one of full-length PAX3::FOXO1 is currently unavailable, potentially owing to its extensive low-complexity regions. Therefore, we employed AlphaFold2 (AF2) to predict the structure of PAX3::FOXO1 and to construct the initial model of the PAX3::FOXO1–DNA complex for subsequent atomistic simulations^20^.

To conduct the MD simulations, we used GROMACS version 2022.2^21^, and generated the protein topology using the CHARMM36 force field^22^. Each system was solvated in a cubic simulation box of 18 × 18 × 18 nm³ using the TIP3P water model^23^. Sodium and chloride ions were added to neutralize the systems and to achieve a final NaCl concentration of 0.15 M, and pH is 7.4, thereby approximating physiological ionic strength. Before the production simulations, each system had undergone energy minimization using the steepest-descent algorithm to eliminate unfavourable contacts and steric clashes. The systems were subsequently equilibrated under constant-volume, constant-temperature (NVT) and constant-pressure, constant-temperature (NPT) ensembles for 5 ns each. The temperature was maintained at 300K using a velocity-rescaling thermostat ^24,25^ while the pressure at 1 bar using the Parrinello–Rahman barostat with isotropic pressure coupling^26^. Subsequently, production MD simulations were performed under the periodic boundary conditions to minimize finite-size and boundary effects. To improve statistical sampling, three independent, unbiased MD trajectories were generated for each system, with each trajectory extended to 1 μs with 2 fs time step. Electrostatic and van der Waals interactions were truncated at 1 nm, with neighbour lists updated every 20 steps with dispersion correction. Long-range electrostatics was treated with particle-mesh Ewald (PME)^27^ using a grid spacing of 1.0 nm and fourth-order interpolation. Covalent bonds involving hydrogens were constrained using LINCS^28^. We visualized and inspected molecular structures and simulation trajectories using Visual Molecular Dynamics (VMD, version 1.9.4)^29^ and PyMOL (version 0.99)^30^.

### 2.2. Trajectory Analysis

To calculate the equilibrium properties, we used 500 ns-1000 ns MD trajectories for analysis with three independent replicates. We employed GROMACS as well as Python-based tools for data processing and quantitative analysis. Results have been reported as the mean ± standard error of the mean (SEM) for all three independent replicates.

#### 2.2.1. Root-Mean-Square-Deviation, Radius of Gyration, Solvent Accessible Surface Area

We used the “*gmx_rms”* module to assess system equilibration and characterized the structural changes associated with DNA binding, the backbone root-mean-square deviation (RMSD). The radius of gyration (Rg) and solvent-accessible surface area (SASA) were calculated using the *“gmx_gyrate”* and *“gmx_sasa”* modules, respectively. These structural metrics were used to monitor the conformational stability, overall compactness, and solvent exposure of PAX3::FOXO1, PAX3::FOXO1-DNA complex, and to evaluate how DNA binding influenced its structural organization and conformational dynamics.

#### 2.2.2. Hydrogen Bonding Interaction

Hydrogen-bond (H-bond) interactions in the apo PAX3::FOXO1 and DNA-bound PAX3::FOXO1–DNA systems were analysed from the MD trajectories using the MDAnalysis package and “HydrogenBondAnalysis” module. H-bonds were identified using geometric criteria based on a donor–acceptor distance of ≤ 3.5Å and a hydrogen donor–acceptor angle threshold of ≥ 150°^31^. The number of H-bonds were calculated for each trajectory frame to characterize their temporal evolution throughout the simulations. We analysed intra- and intermolecular H-bond interactions separately to distinguish the contacts within PAX3::FOXO1 from those formed between PAX3::FOXO1 and DNA.

#### 2.2.3. Salt-bridge Interaction

Salt-bridge interactions were analysed from MD trajectories using Python scripts implemented with the MDAnalysis package (version 2.10.0)^32^. Acidic residues such as Asp and Glu were defined by their side-chain oxygen atoms (OD1, OD2, OE1, OE2), while basic residues, namely Arg, Lys, and His were defined by their side-chain nitrogen atoms (NH1, NH2, NZ, ND1, NE2). Pairwise distances between acidic and basic atoms were computed for each trajectory frame using a distance-based criterion. A salt bridge was considered to be formed when the distance between any pair of oppositely charged atoms was ≤ 4.0Å^33^. To avoid overcounting, unique residue–residue pairs were identified for each frame, ensuring that multiple atomic contacts within the same residue pair were counted as a single interaction. Both intra- and intermolecular salt-bridge interactions were evaluated, along with region-specific analyses to probe localized interaction patterns.

#### 2.2.4. Cation-π Interaction

Cation-π interactions present in both PAX3::FOXO1 and PAX3::FOXO1-DNA were analysed using Python scripts with the MDAnalysis package. Side chains of lysine (Lys) and arginine (Arg) residues acted as the positively charged centres, while the side chains of aromatic amino acids, including phenylalanine (Phe), tyrosine (Tyr), tryptophan (Trp), and DNA bases served as the π (aromatic) systems. For each trajectory frame (sampled at 10-frame intervals), the centre of mass of each aromatic residue or nucleotide base was calculated using all heavy atoms. A cation-π interaction was counted if the distance between a positive (+) centre and an aromatic centre was ≤ 5.0Å^34^. To avoid double-counting, unique residue pairs per frame were tracked, and multiple contacts between the same pair were counted as one. All the identified cation-π interactions were classified into two groups: protein-protein and protein-DNA, based on the aromatic partner.

#### 2.2.5. Inter-molecular Contact Map Analysis

To identify the key residues of PAX3::FOXO1 involved in direct DNA interactions, a residue-wise interaction map was generated based on interatomic distances. The analysis was performed using Python scripts with the MDAnalysis package. Pairwise distances were calculated between all heavy atoms of PAX3::FOXO1 residues and DNA nucleotides, and the minimum interatomic distance for each residue–nucleotide pair was retained to represent the closest contact. These minimum distances were subsequently assembled into residue–nucleotide distance matrices. A distance cutoff of 4.5 Å was applied to identify close-range non-covalent contacts^35^. This threshold encompasses a range of intermolecular interactions, including hydrogen bonds (typically ∼2.5–3.5 Å), salt bridges and other electrostatic contacts (∼3–4 Å), and van der Waals contacts (∼3.5–4.5 Å). The interaction maps were color-coded according to the minimum interatomic distances between residue–nucleotide pairs, thereby enabling visualization of the spatial proximity and distribution of contacts across the PAX3::FOXO1–DNA interface. This approach facilitated systematic characterization of the DNA-binding interface and identification of PAX3::FOXO1 residues that maintain close contacts with DNA throughout the simulation.

#### 2.2.6. Secondary Structure Analysis

To characterize DNA-binding-induced secondary structure transitions in PAX3::FOXO1, we carried out secondary-structure assignments using the Define Secondary Structure of Proteins (DSSP) algorithm implemented in the MDTraj Python package^36^. PAX3::FOXO1 and PAX3::FOXO1–DNA systems were analysed using the “*compute_dssp*” function to assign residue-level secondary structures throughout the simulations. The assigned structures were subsequently grouped into three major categories: α-helices (H), extended β-strands (E) and unstructured regions (C). The temporal evolution of these secondary-structure categories was then quantified to characterize changes in the secondary-structure composition and organization of PAX3::FOXO1 upon DNA binding.

#### 2.2.7. Principal Component Analysis (PCA)

To characterize the dominant collective motions of PAX3::FOXO1 in its apo and DNA-bound state, Principal Component Analysis (PCA) was performed using the equilibrated portions of MD simulation trajectories. PCA is based on positional fluctuations of the protein Cα atoms, which allows calculating a covariance matrix following the equation-1, as mentioned below.

The covariance, *C_ij_*, is defined as:

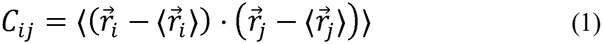

*r⃗_i_* and *r⃗_j_* represent the position vectors of atoms i and j, respectively^37,38^.

The first two principal components (PC1 and PC2), corresponding to the dominant collective motions, were used to construct a two-dimensional free energy landscape (FEL) for each system. The resulting landscape represents the conformational distribution sampled during the equilibrium phase of simulations, with each point corresponding to a projected protein conformation and the colour scale indicating its relative free energy. Free energy was calculated as:

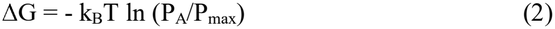

Where ΔG is change in free energy; k_B_ is the Boltzmann constant; T is the temperature in kelvin; P_A_ and P_max_ denote the probability density function of conformation A, and the most probable state, respectively. This normalization sets the free energy of the most populated region to zero, allowing comparison of the relative free energies and conformational preferences sampled by apo and DNA-bound PAX3::FOXO1^39^.

#### 2.2.8. Dynamic Cross-correlation Matrix

To identify the coupling of motions among different regions of PAX3::FOXO1, a dynamic cross-correlation matrix (DCCM) was calculated only for the protein Cα atoms using equation-3. The cross-correlation coefficient was obtained by normalizing the covariance between the positional fluctuations of Cα atoms of proteins.

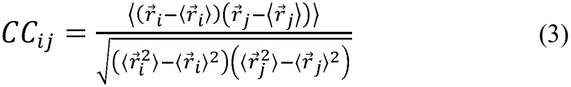

where *r⃗_i_* and *r⃗_j_* are the position vectors of Cα atoms of amino acids i and j, respectively. The resulting DCCM values range from −1 to +1 and describe the extent and direction of correlated residue motions. Positive values indicate concerted motions in the same direction, whereas negative values indicate anti-correlated motions in opposite directions. In the DCCM heat maps, these correlations were represented by a colour gradient^37^.

## 3. RESULTS

### 3.1. Structural equilibration of PAX3::FOXO1 in its apo and DNA-bound state

To characterize structural evolution and conformational dynamics of PAX3::FOXO1 upon binding to its cognate DNA sequence [5′-ACATAATCGATTATG-3′^19^ (PDB ID: 3CMY)], we performed three independent 1 μs all-atom MD simulations for both free PAX3::FOXO1 and its DNA-bound complex, PAX3::FOXO1–DNA. Since so far, there is no experimentally elucidated full-length structure of PAX3::FOXO1 available, we employed AlphaFold2 to obtain a predicted structure, providing the initial atomic coordinates to run the simulations (Figure. 1A, S1). With the μs-scale MD trajectories, we assessed structural evolution followed by equilibration for calculating the RMSD of the protein backbone atoms only with respect to the corresponding initial structure. Both PAX3::FOXO1 and PAX3::FOXO1–DNA complex exhibited a similar RMSD profile, characterized by a rapid increase during the initial ∼100 ns, followed by minor fluctuation due to structural rearrangement until approximately 500 ns (Figure. 1D). Beyond this point, the RMSD values reached a stable plateau and remained nearly steady for the remainder of the simulations, with average equilibrium values of 3.86 ± 0.13 nm for free PAX3::FOXO1 and 4.04 ± 0.16 nm for the PAX3::FOXO1–DNA. The highly consistent RMSD profiles were observed across all three independent trajectories of individual systems, which demonstrated the reproducibility of the simulations as well as confirmed that both systems attained a stable equilibrium state (Figure. S2A, S2B). Based on these observations, the simulation trajectories were divided into two phases: an early equilibration phase (0–500 ns), during which substantial structural relaxation occurred, and an equilibrium phase (500–1000 ns), representing well-equilibrated conformations. Unless otherwise stated, all subsequent structural and dynamic analyses, including the R_g_, SASA, and intermolecular interaction analyses, were performed using the equilibrium trajectories (500–1000 ns).

**Figure 1.**
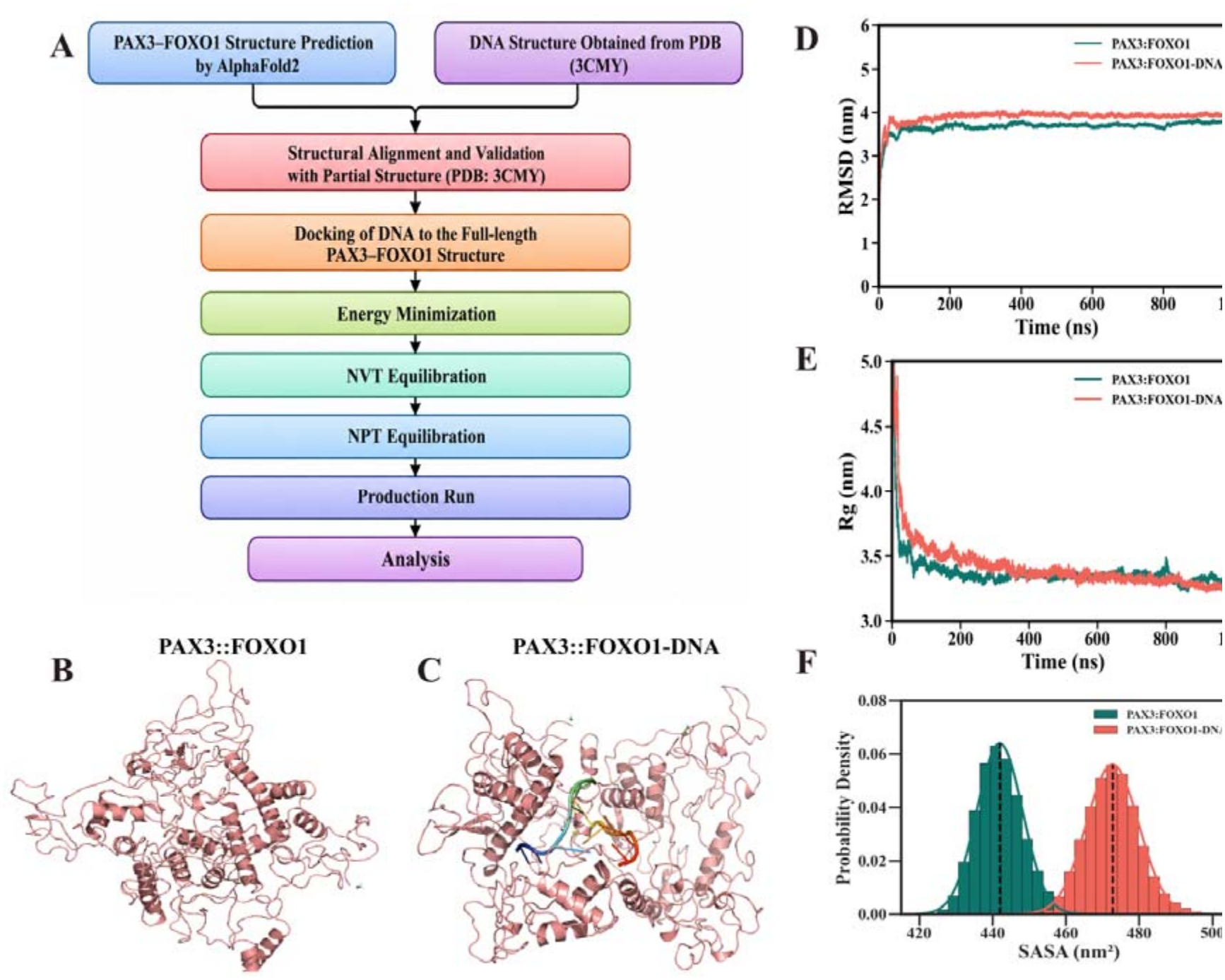
Work flow of molecular modelling, simulation, and analysis. (A) Computational workflow for MD simulation studies of PAX3::FOXO1 and its DNA-bound form; (B) Atomistic structure of PAX3::FOXO1, and (C) PAX3::FOXO1-DNA at the end of 1μs MD simulation; (D) Plot of backbone RMSD vs simulation time; (E) Plot of radius of gyration (Rg) vs simulation time; (F) SASA probability distributions for PAX3::FOXO1 (teal) and PAX3::FOXO1–DNA complex (coral).

### 3.2. PAX3::FOXO1 undergoes conformational transition upon DNA binding

To investigate how DNA binding influences the global conformation of PAX3::FOXO1, we first quantified its compactness by calculating the R_g_ throughout the MD trajectories using GROMACS analysis tools. During the equilibrium phase, the average R_g_ values, obtained from three independent simulations, were 2.71 ± 0.02 nm for apo PAX3::FOXO1 and 2.66 ± 0.06 nm for the PAX3::FOXO1– DNA complex, indicating that DNA binding does not substantially alter the overall compactness of the protein (Figure. 1E). To further characterize the DNA-induced conformational changes, we calculated SASA of both the systems. Frame-by-frame SASA analysis revealed a rapid decrease during the initial 100 ns of simulation for both systems, reflecting structural relaxation and compaction following equilibration. Thereafter, the SASA values gradually stabilized after approximately 500 ns, consistent with the equilibration behaviour observed in the RMSD profiles. Quantitative analysis over the equilibrium trajectory period showed that the PAX3::FOXO1–DNA possesses a significantly larger solvent-accessible surface area (476.7 ± 4.1 nm²) than free PAX3::FOXO1 (454.5 ± 10.4 nm²) (Figure. 1F); a trend consistently observed across all three independent simulations (Figure. S2E, S2F, and S3). These results indicate that DNA binding induces a global conformational reorganization rather than simple compaction of the fusion protein.

### 3.3. Redistribution of non-bonded interaction network drives conformational transition of PAX3::FOXO1 upon binding to DNA

To elucidate the molecular interactions underlying DNA-binding-induced conformational transitions in PAX3::FOXO1, we analysed intra- and intermolecular non-bonded contacts in the apo and DNA-bound states. A contact was defined as the presence of at least one pair of heavy atoms separated by ≤4.5 Å, between a PAX3::FOXO1 residue and a DNA nucleotide (intermolecular). Residues without such contacts were classified as non-interacting. For intramolecular distance map, contacts were defined by calculating pairwise distances between the COMs of sidechain atoms of all residue pairs.

Intramolecular distance map analysis revealed DNA-binding-induced rearrangement of residue– residue contacts. In the apo state, residues 12–17, 60–65, and 110–120 interacted with residues 515– 522, 740–748, and 690–697 (Figure. 2B), respectively; these interactions were absent in the DNA-bound state. Conversely, DNA binding promoted new interactions between residues 41–50, 84–86, 109–111, and 147–151 and residues 463–469, 476–496, 686–693, and 677–688, respectively, which were not observed in the apo state (Figure. 2C, S4,S5).

**Figure 2.**
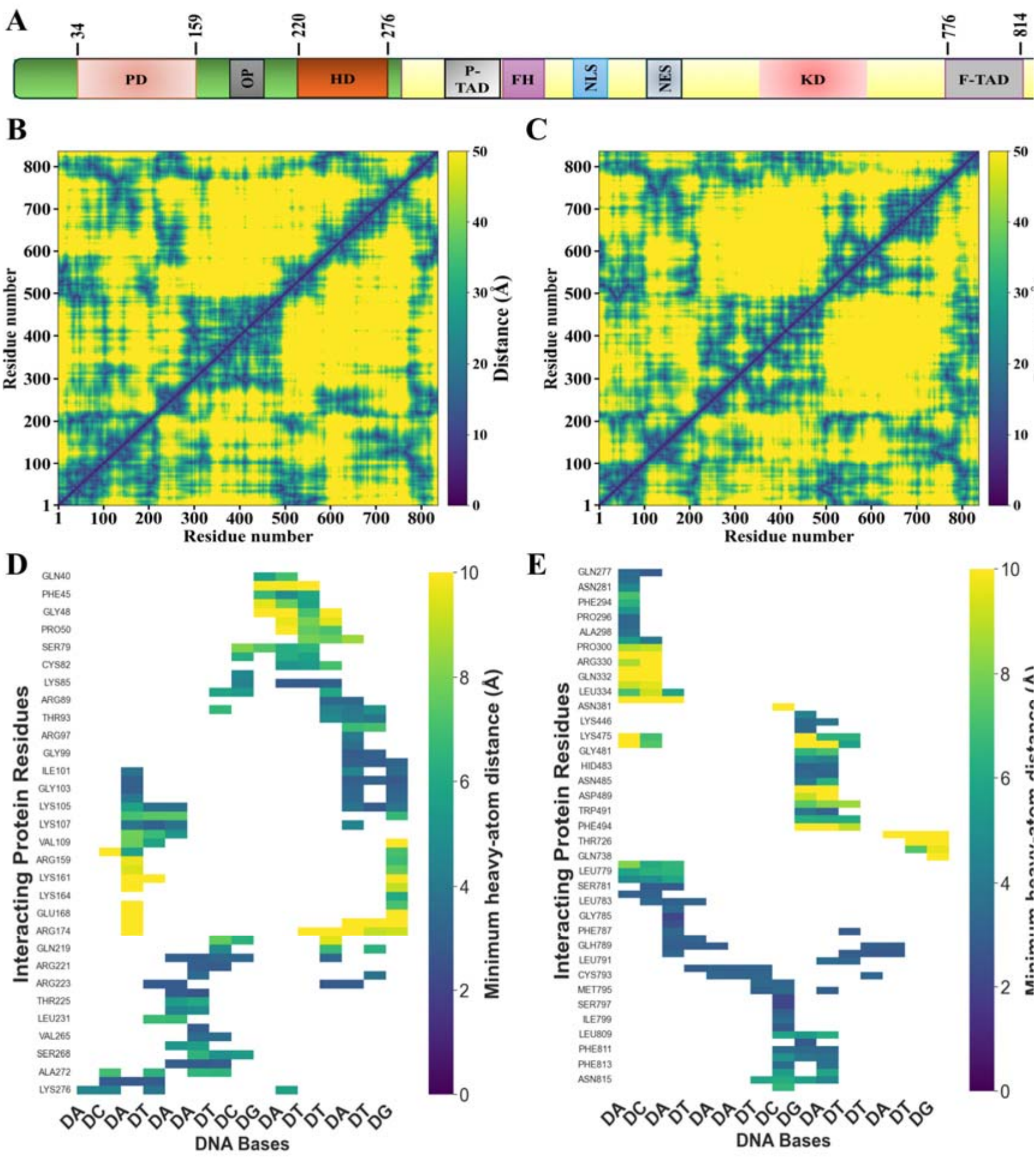
Intra- and Intermolecular Contact Map Analysis. (A) Schematic representation of the domain organization of PAX3::FOXO1, with the DNA-binding domain (DBD) highlighted in green and the low-complexity domain (LCD) in yellow. Abbreviations: PD, Paired box domain; OP, octapeptide motif; HD, homeobox domain; P-TAD, PAX3 transactivation domain; FH, Forkhead domain; KD, KIX-binding domain; F-TAD, FOXO1 transactivation domain; NLS, nuclear localization signal; NES, nuclear export signal. (B, C) Residue–Residue contact map of PAX3::FOXO1 and PAX3::FOXO1–DNA, respectively; (D, E) Protein–DNA contact maps in DBD and LCD, respectively. The colour scale represents the minimum heavy-atom distance (Å) of each protein residue and DNA base, with shorter distances indicated by darker colours and progressively longer distances by lighter colours. Only protein residues exhibiting detectable contacts with DNA are shown.

Now for the intermolecular contact map, a total of 129 residues were found to be in contact with DNA (59 residues from DBD,70 residues from LCD), predominantly comprising of positively charged amino acids, more specifically arginine and lysine, highlighting the dominant role of electrostatic interactions in stabilizing the protein–DNA complex. Residue-level analysis revealed that in DBD (Figure. 2D,S6) Ala100, Gly102, Gly103, Arg220, Arg223, Thr224, Arg262, Val265, and Asn269 form persistent contacts with the DNA backbone with several interactions exhibiting heavy-atom distances nearly 2.5 Å. These residues therefore constitute the principal DNA-binding interface and are likely critical for maintaining the stability of PAX3::FOXO1–DNA complex. Interestingly, the LCD displayed a slightly larger interaction interface (Figure. 2E,S7), with 70 residues participating in contacts with DNA. A prominent interaction hotspot was identified spanning Asp782 to Arg800, where residues Arg790 and Arg800 exhibit particularly strong and persistent interactions with the DNA. These observations suggest that, in addition to the canonical DBD-mediated recognition, the FOXO1-derived LCD establishes extensive contacts with DNA that may contribute to the DNA-induced conformational stabilization and functional regulation of PAX3::FOXO1.

We next focussed on deciphering the nature of the aforementioned non-bonded interactions stabilizing the PAX3::FOXO1-DNA interaction. In both protein and DNA, primarily three different kinds of non-bonded interactions, including hydrogen bonds (HBs), salt-bridges, and cation–π interactions play a pivotal role in determining their structure, dynamics, and specificity.

We first quantified the number of H-bonds present in both PAX3::FOXO1 and PAX3::FOXO1-DNA, considering only the equilibrated portion of their MD trajectories. Our analysis revealed a reduction of ∼23 intramolecular HBs upon DNA binding, with the total number decreasing from 407 ± 5 in PAX3::FOXO1 to 384 ± 3 in the PAX3::FOXO1–DNA complex (Figure. 3A,S8A,S8B). To further elucidate the regional distribution of these changes, we performed a domain-wise analysis of the DBD and the LCD (Figure. 2A). DNA binding was accompanied by decrease of ∼7 intramolecular HBs in the DBD, from 154 ± 4 to 147 ± 2 (Figure. 3B,S8C,S8D), whereas the LCD exhibited a reduction of ∼11 HBs, from 200 ± 5 to 189 ± 5 (Figure. 3C,S8E,S8F). Notably, the loss of intramolecular HBs was largely compensated for by the formation of new intermolecular HBs between PAX3::FOXO1 and DNA, averaging 23 ± 2, of which approximately 13 ± 1 and 10 ± were associated with the DBD and LCD, respectively (Table-S1, Figure S11A). These findings indicate that DNA binding induces a substantial redistribution of the HB network, both between intramolecular and intermolecular interactions and between the DBD and the LCD. Despite these rearrangements, the overall number of HBs in PAX3::FOXO1 and PAX3::FOXO1–DNA systems remained comparable, suggesting that DNA binding reorganizes the existing HB network rather than substantially altering the total number of hydrogen-bond interactions.

**Figure 3.**
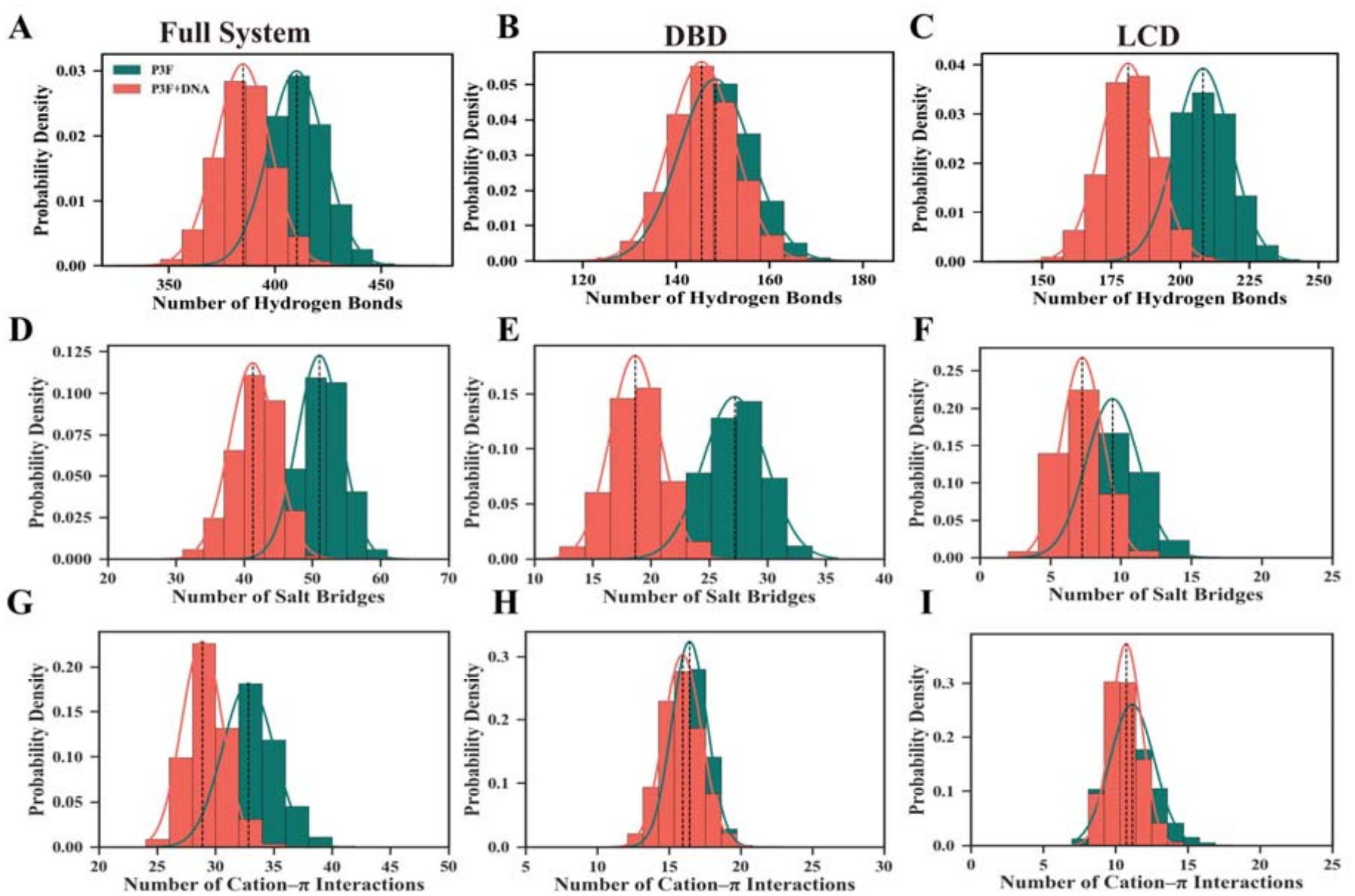
Analysis of intramolecular non-covalent interactions in PAX3::FOXO1(teal) and PAX3::FOXO1-DNA (salmon). (A-C) Probability density of the number of intramolecular hydrogen bonds; (D-F) salt bridges; (G-I) cation-π interactions. Left column represents full-length protein, middle column DBD, and right column LCD. Solid curves are the Gaussian fits to the corresponding distribution, and the vertical dashed lines mark the respective mean values.

We next examined changes in salt-bridge interactions associated with the conformational transition of PAX3::FOXO1 upon DNA binding. Salt bridges were identified between oppositely charged residues (Asp/Glu and Arg/Lys/His) using a distance-based criterion, whereby a salt bridge was defined when the centroids of the side chains of two oppositely charged residues were separated by ≤ 4.0 Å^33^. Our analysis revealed that unbound PAX3::FOXO1 exhibited 51 ± 4 intramolecular salt bridges, whereas the DNA-bound complex exhibited 43 ± 2, corresponding to ∼16% reduction in intramolecular salt-bridge interactions upon DNA binding (Figure. 3D,S9A,S9B). To further characterize the regional distribution of these interactions, we analysed salt bridges separately in the DBD and LCD, considering both intramolecular and intermolecular interactions. The DBD exhibited a reduction in intramolecular salt bridges upon DNA binding, from 23 ± 2 in unbound PAX3::FOXO1 to 20 ± 1 in the PAX3::FOXO1–DNA complex (Figure. 3E,S9C,S9D and Table S1). In contrast, the number of salt bridges in the LCD remained unchanged between the two systems (7 ± 1 and 7 ± 0.5, respectively; Figure 3F,S9E,S9F and Table S1). The ten salt bridges with the highest occupancy in unbound PAX3::FOXO1 and its DNA-bound complex are listed in Supplementary Table S4. Notably, the reduction in intramolecular salt bridges was accompanied by the formation of new intermolecular salt bridges between PAX3::FOXO1 and the DNA phosphate backbone, averaging 7 ± 1 per complex. These intermolecular interactions were predominantly contributed by the DBD (6 ± 0.1), whereas the LCD contributed comparatively few salt bridges (1 ± 0.3; Table S1, Figure S11B). Collectively, these findings indicate that DNA binding is associated with a redistribution of salt-bridge interactions from intramolecular contacts within PAX3::FOXO1 toward intermolecular contacts with DNA, with the DBD serving as the predominant contributor to protein–DNA salt-bridge interactions.

We next investigated cation–π interactions, a class of non-covalent interactions involving the association of positively charged groups with aromatic π-systems in a favourable spatial orientation (see Methods for details). Our analysis revealed an approximately 15% decrease in the total number of intramolecular cations–π interactions upon DNA binding, from 35 ± 1 in unbound PAX3::FOXO1 to 29 ± 0.5 in the PAX3::FOXO1–DNA complex (Figure. 3G,S10A,S10B). Domain-wise analysis showed that number of cations–π interaction in DBD of PAX3::FOXO1 (17 ± 0.5), upon binding to DNA (16 ± 0.1) (Figure. 3H,S10C,S10D). In contrast, the LCD maintained a comparable number of interactions, approximately 13 ± 0.8 in PAX3::FOXO1 and 11 ± 0.8 in PAX3::FOXO1–DNA complex (Figure. 3I,S10E,S10F and Table S1). In addition to these intramolecular interactions, we identified 10 ± 1 intermolecular cation–π interactions between PAX3::FOXO1 and DNA. These interactions were also predominantly contributed by the DBD (7 ± 0.4), with a smaller contribution from the LCD (3 ± 0.4; Supplementary Table S1, Figure S11C). Despite their formation upon complex assembly, intermolecular cation–π interactions remained less numerous than intramolecular interactions. The ten cation–π interactions with the highest occupancy in unbound PAX3::FOXO1 and its DNA-bound complex are listed in Supplementary Table S3. Collectively, these results suggest that DNA binding is associated with a decrease in intramolecular cation–π interactions, alongside the establishment of additional intermolecular contacts with DNA.

Our non-bonded interaction analysis demonstrate that DNA binding induces substantial reorganization of the non-bonded interaction networks within PAX3::FOXO1. The overall numbers of HBs and salt bridges and cation–π interactions remained largely comparable between the unbound and DNA-bound states; this apparent conservation was accompanied by a redistribution of interactions from intramolecular to intermolecular contacts with DNA. Domain-wise analysis further reveals distinct contributions of the two regions to these interaction networks: the LCD predominantly contributed to hydrogen bonding, whereas the DBD was the major contributor to salt-bridge and cation–π interactions in both apo PAX3::FOXO1 and its DNA-bound complex. Together, these findings highlight the differential roles of the DBD and LCD in reorganizing the non-bonded interaction networks associated with DNA binding.

### 3.4. DNA-binding does not alter the overall secondary structure, but induces local structural motifs in PAX3::FOXO1

We next investigated how the aforementioned reorganization of non-bonded interactions within PAX3::FOXO1 influences its secondary structure upon DNA binding. To characterize these conformational changes, residue-wise secondary structure assignments were performed throughout the MD trajectories using the DSSP algorithm (Figure. 4,S12,S13). Both the unbound PAX3::FOXO1 and DNA-bound PAX3::FOXO1 complex were predominantly characterized by random coil conformations, accounting for 70 ± 0.2% and 71 ± 0.6%, respectively (Figure. S15B). The α-helix and β-sheet contents were 25.6 ± 0.4% and 4.0 ± 0.3%, respectively, in the unbound state, compared with 24.6 ± 0.6% and 4.4 ± 0.3% in the DNA-bound state (Figure. S15A, C, Table S2). Thus, the overall secondary structure composition remained largely unchanged upon DNA binding. Nevertheless, residue-level analysis revealed localized conformational transitions, suggesting that DNA binding promotes structural reorganization in specific regions of the protein. Subsequently, to characterize these local changes in greater detail, domain-wise secondary structure analyses were performed to assess the conformational behaviour of individual regions of PAX3::FOXO1.

**Figure 4.**
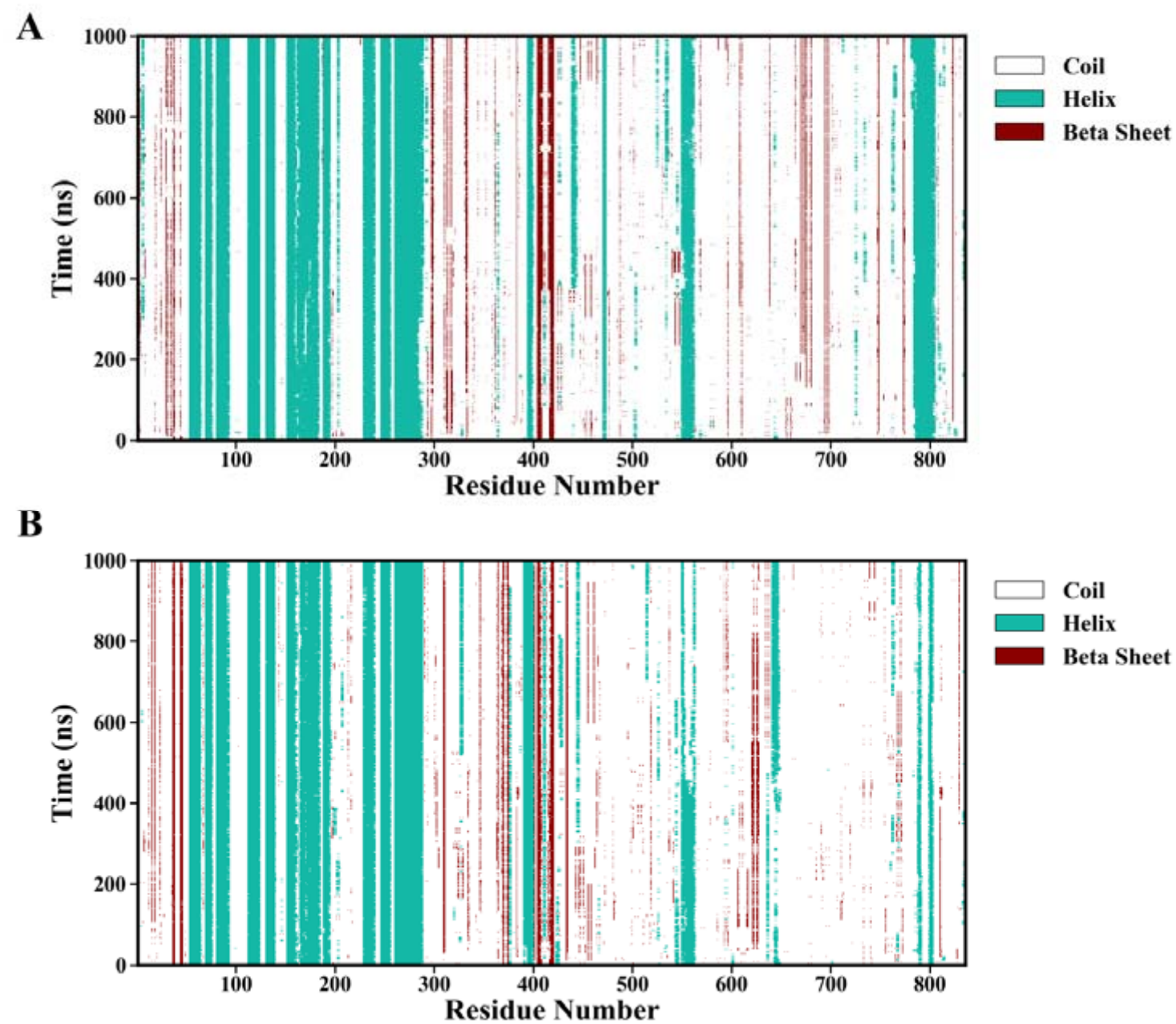
Evolution of secondary structure with the simulation time. (A) Secondary structure evolution of PAX3::FOXO1, and (B) its DNA bound complex (B). Secondary structure has been represented with color-coded as α-helix (cyan), β-sheet (red), and coil (white).

In the DBD, the unbound protein exhibited comparable proportions of α-helical (50.1 ± 0.2%) and random coil (48.3 ± 0.5%) structures, whereas the β-sheet content was minimal (1.2 ± 0.7%). Upon DNA binding, the α-helical content (50.0 ± 0.3%) and random coil content (47.0 ± 0.5%) remained essentially unchanged, accompanied by minor increase in β-sheet content to 3.2 ± 0.7% (Figure. S15; Table S2). This redistribution indicates a localized coil-to-β-sheet transition within the DBD. Consistent with this observation, residues 37–39 and 44–46, which predominantly adapted random coil conformations in unbound PAX3::FOXO1 (Figure. S14 A-C), underwent a clear transition to β-sheet structures in the DNA-bound state (Figure. S14 D-F). Notably, these residues are located at the protein–DNA interface and exhibited pronounced time-dependent conformational rearrangements during the simulation, suggesting that DNA binding is associated with localized structural ordering within the DBD.

A similar analysis of the low-complexity domain (LCD) revealed that random coil conformations predominated in both unbound PAX3::FOXO1 (81.5 ± 0.5%) and the DNA-bound complex (83.2 ± 0.6%), consistent with the intrinsically disordered nature of this region. The β-sheet content was relatively higher in the LCD than in the DBD and remained largely unchanged upon DNA binding. In contrast, the α-helical content was substantially lower in the LCD than in the DBD and remained similar in the unbound state (13.5 ± 0.6%) and in the DNA-bound state (12.0 ± 1.1%). However, interestingly, in the transactivation domain (TAD), which plays a pivotal role in recruiting transcriptional machineries, residues 788-797 predominantly adapted α-helical conformations in unbound PAX3::FOXO1 (Figure. S14 G-I), but transitioned to a more random coil conformation with two short α-helical segments, upon DNA binding (Figure. S14 J-L). This altered conformational state persisted throughout the 500-1000 ns MD simulation, indicating that the transition was sustained over the simulated timescale rather than representing a brief structural fluctuation.

Collectively, these findings demonstrate that DNA binding induces subtle but domain-specific secondary structure rearrangements within PAX3::FOXO1, despite preserving its overall secondary structure composition. The DBD exhibits localized β-sheet formation, whereas the TAD and LCD display a reduction in α-helical content and corresponding changes in conformational organization. These observations suggest that DNA binding is associated with localized structural adaptations across distinct regions of PAX3::FOXO1 rather than a global secondary structure transition.

### 3.5. DNA-binding alters the dynamics as well as conformational states of PAX3::FOXO1

To investigate the effect on correlated motions among different regions of PAX3::FOXO1 in its free and DNA-bound state (Figure. 5A, 5B, S16 and S17), the dynamic cross-correlation matrix (DCCM) analysis was performed using MDAnalysis tool in Python. DNA binding markedly altered the correlated motion of the protein at several regions that were positively correlated in the unbound state becoming anti-correlated in the DNA-bound complex. DBD (residues 21-50) displayed pronounced dynamic coupling with amino acids 651-660 in LCD, highlighting its role in mediating long-range intramolecular communication. Furthermore, residues 100-150 within the DBD remained dynamically connected to the distal C-terminal segment (residues 760-770) (Figure. 5C, 5D). These regions became anti-correlated in DNA bound state. Comparison of correlation maps revealed that DNA binding induced a positive correlation emerging across multiple regions of the protein. These changes were especially evident in the DBD (Figure. 5C), where the residues 100-200 appeared to be the principal DBD region mediating interactions with a set of amino acids in the LCD, including residues 387–396, 437–446, and 747–756. Positively correlated motions in the DNA-bound state, indicating enhanced long-range dynamic coupling between the DNA-binding domain and distal regions of the LCD (Figure. 5D). Collectively, these findings indicate that DNA recognition induces extensive redistribution of correlated motions across the protein, establishing communication pathways between the DBD and remote structural regions.

**Figure 5.**
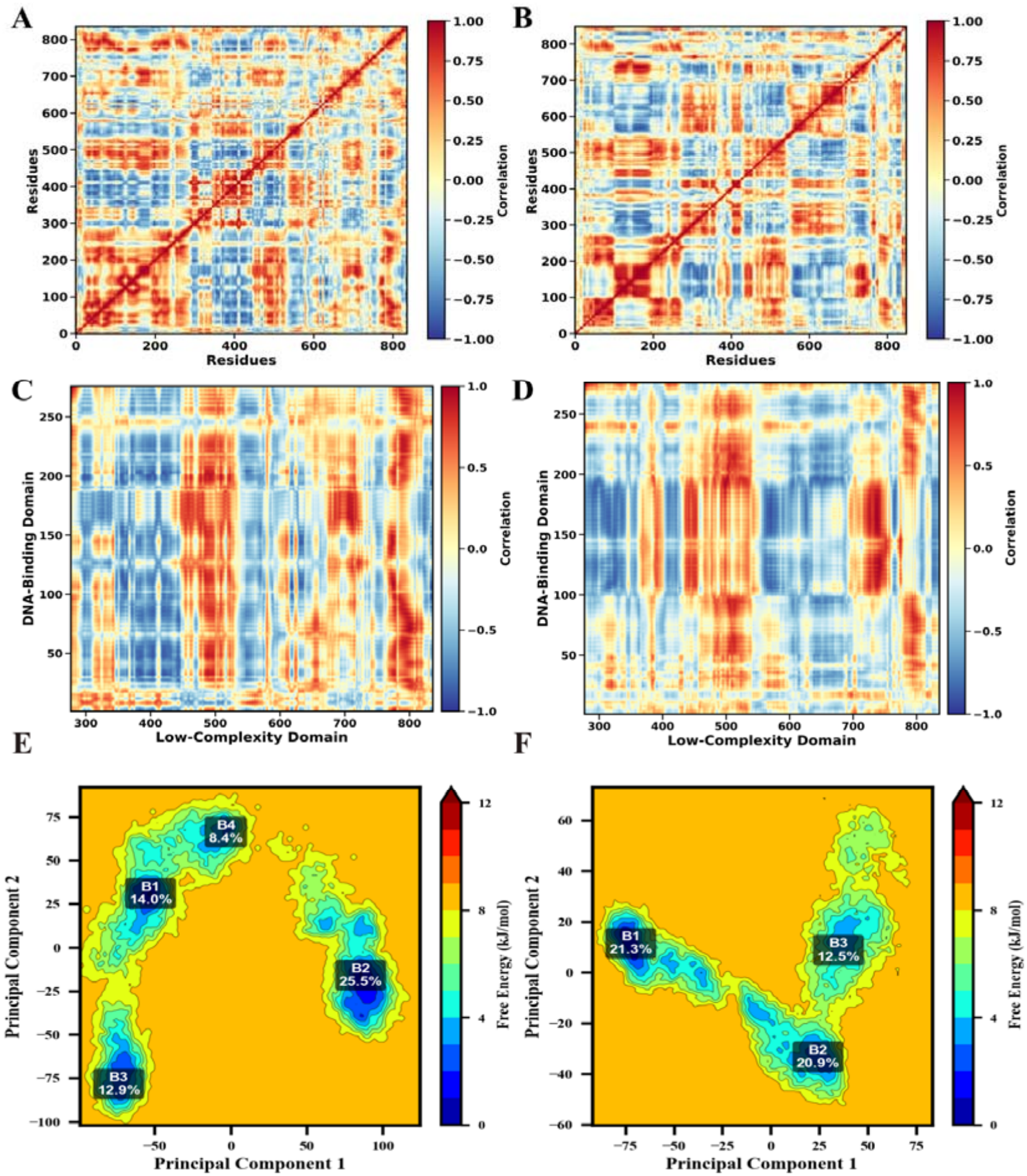
Dynamic cross-correlation matrix (DCCM) and Principle Component Analysis of PAX3::FOXO1 and PAX3::FOXO1-DNA. (A, B): DCCM map for the full-length PAX3::FOXO1 and PAX3::FOXO1-DNA, respectively; (C,D): Inter-domain DCCM map between the DBD and the LCD in the PAX3:FOXO1, and PAX3:FOXO1-DNA, respectively; The colour bar represents the value of correlation coefficient, ranging from −1 (blue, anti-correlated motions) to +1 (red, positively correlated motions), with values near 0 (white) indicating weak or no correlation between residue motions; (E,F): Free-energy landscapes of PAX3::FOXO1 and PAX3::FOXO1–DNA. Two-dimensional free-energy landscapes obtained by projecting the conformational ensembles onto the first two principal components (PC1 and PC2). The colour scale indicates relative free energy, with blue denoting low-energy, highly populated conformational states and red indicating higher-energy, less populated states.

We next investigated the effects of DNA binding on the conformational landscape and dominant collective motions of PAX3::FOXO1 using principal component analysis (PCA) of both unbound PAX3::FOXO1 and the PAX3::FOXO1–DNA complex. Only the equilibrated portions of the respective MD trajectories were considered for this analysis. As the first two principal components (PC1 and PC2) capture a substantial fraction of the conformational variance in many protein systems, we examined the PC1–PC2 projection plots, with the colour scale representing the relative free energy of the sampled conformations. Both apo PAX3::FOXO1 and its DNA-bound form (Figure. 5E, 5F, and S18) exhibited heterogeneous conformational landscapes characterized by multiple distinct low-energy basins. The unbound protein displayed four prominent low-energy basins located in distinct regions of the landscape, with estimated populations of approximately 14% (B1), 25% (B2), 12% (B3), and 8% (B4) (Figure. 5E). In contrast, the DNA-bound complex exhibited three prominent low-energy basins, with estimated populations of approximately 21% (B1), 21% (B2), and 12% (B3) (Figure. 5F). These observations indicate that unbound PAX3:FOXO1 samples multiple conformational sub-states and that DNA binding is accompanied by a reorganization of its conformational landscape, reflected in changes in the number, population, and locations of the prominent low-energy basins. The redistribution of these basins suggests that DNA association alters the conformational ensemble and may modulate the dominant collective motions of PAX3:FOXO1.

## 4. DISCUSSIONS

Although the overall size of PAX3::FOXO1 remained similar upon binding to its cognate DNA sequence, substantial differences in its global folding and dynamics were observed, with the DNA-bound complex exhibiting greater solvent accessible surface area than the unbound protein. Previously, it has been reported for other protein-DNA systems to alter overall folding of a protein, but it can either increase or decrease SASA, depending on the specific protein–DNA pair^40^. Regardless of the direction of SASA change, such transitions can involve extensive reorganization of non-covalent interactions. As in our study, the total numbers of HBs, cation–π interactions and salt bridges remained broadly comparable between unbound PAX3::FOXO1 and its DNA-bound complex, despite substantial redistribution of these interactions from intramolecular contacts to intermolecular interactions with DNA. This observation is consistent with previous MD simulation studies of transcription factor–DNA complexes, which have demonstrated that HBs and salt bridges can undergo dynamic breaking and reformation through the exchange of interaction partners^41^. However, we must note that not only the DBD of PAX3::FOXO1 participates in protein-DNA interaction but also the LCD, which was often presumed not to interact with DNA, significantly contributes to inter-molecular interaction. This has also been evident in a recent study by Abidi et al., which has experimentally demonstrated the presence transient contacts between DNA and LCD of TFs playing a key role in determining its specificity to its cognate DNA sequence^42^.

The redistribution of non-covalent interactions was accompanied by localized secondary-structure transitions in PAX3::FOXO1. Specifically, residues 37–45, located at the DBD–DNA interface, transitioned from a predominantly random-coil conformation to a more stable β-sheet structure, whereas Residues 776–814 within the TAD underwent substantial structural remodelling, transitioning from a continuous α-helical conformation to a random-coil structure with two short α-helical segments. These changes suggest that DNA binding is associated not only with structural reorganization at the DNA-recognition interface but also with alterations in the conformational organization of the distal TAD. Such structural plasticity may be functionally relevant to transcriptional regulation, particularly given the intrinsically disordered character of many TADs. For example, previous studies of p53 have demonstrated that its TAD can transiently adapt helical conformations rather than remaining entirely disordered^43^. The conformational rearrangements observed in the TAD of PAX3::FOXO1 may also similarly contribute to its structural adaptability and potentially facilitate interactions with transcriptional regulators, including BRD4 and p300. However, the extent to which these structural transitions directly influence co-regulator recruitment remains to be established experimentally.

Not only the structure but also the dynamics of PAX3::FOXO1 got significantly impacted upon DNA binding, as obtained from DCCM analysis. Notably, residue clusters within the DBD and LCD that exhibited predominantly anti-correlated motions in the unbound state displayed increased correlated motion in the DNA-bound complex. This shift suggests enhanced dynamic coupling between these two regions following DNA recognition. Such long-range coupling provides a potential mechanism through which DNA engagement at the DBD could modulate the conformational behaviour of the distal LCD without requiring substantial changes in the overall dimensions of the protein. The observation that these dynamic changes occurred despite the largely invariant overall protein size further supports a model in which DNA binding reorganizes internal structure rather than inducing a simple global expansion or compaction. Similar long-range dynamic coupling between DNA-binding domains and distal intrinsically disordered regions has been experimentally shown for other transcription factors, including Sox2 using single molecule-FRET and NMR studies^44^.

## 5. CONCLUSION

Taken together, our findings suggest that DNA recognition by PAX3::FOXO1 may extend beyond a localized binding event to influence the structural and dynamic organization of the entire fusion protein. DNA binding is associated with the redistribution of non-covalent interactions including HBs, salt-bridges, and cation-π interactions, localized secondary-structure transitions, and enhanced dynamic coupling between the DBD and the distal FOXO1-derived LCD. These coordinated changes could provide a potential mechanistic link between DNA recognition and the regulation of transcriptional activity by PAX3::FOXO1. Such long-range structural and dynamic communication may contribute to the aberrant transcriptional regulatory properties of this fusion oncoprotein in ARMS, although the functional consequences of these changes require further experimental validation.

## 6. AUTHORS’ CONTRIBUTION

D.M., D.P.B, and R.P. have run the simulations; D.M. has analysed the data; D.M. and B. K. M co-wrote the manuscript; B.K.M. has conceptualized the idea.

## 7. ACKNOWLEDGEMENTS

We acknowledge the support of Saha Institute of Nuclear Physics, Kolkata, Homi Bhabha National Institute (HBNI), Mumbai, and Department of Atomic Energy, India (RSI-4008). B. K. M also acknowledges the financial support from the Anusandhan National Research Foundation (ANRF), Government of India, under the Prime Minister Early Career Research Grant (PM ECRG) (Grant No.: ANRF/ECRG/2024/001401/CS).

