## Supplementary material for "Specific DNA Recognition Induces Folding Transition of the Oncogenic Fusion Protein PAX3::FOXO1": si

*Corresponding author ([barun.maity@saha.ac.in](mailto:barun.maity@saha.ac.in) )

**1. Preparation of atomistic structure using AlphaFold2.**

As the experimentally resolved structure of PAX3::FOXO1 was not found in any of the repositories, we used the AlphaFold^1^ predicted structure for the simulation. Considering the vastness of the IDR in the protein structure the pTM (Predicted Template Modelling Score) found to be 0.25. To verify the IDR part of the protein we analysed the PONDR (Predictor of Natural Disordered Regions) score by giving the protein sequence in the PONDR server (<https://www.pondr.com> ) using the VSL2 algorithm which predicts both the long and short range disorderness. Most of the structured part of the protein i.e., PD, HD, and TAD domains got the PONDR score below 0.5 suggesting the folded nature of these regions (Figure S1B). The most of the structural domains (HD, PD, and TAD) has the higher pLDDT (predicted local distance difference) score above 70% (Figure S1A). To confirm the structural integrity of the predicted protein structure the AlphaFold predicted structure was structurally aligned with the experimentally resolved HD domain of the PAX3 carrying PDB ID: 3CMY. It was found that the RMSD (Root mean square deviation) to be 0.27, which is considered as a good alignment /modelling score (Figure S1C).

**2. Trajectory Analysis.**

To calculate the equilibrium properties, 500 ns-1000 ns MD trajectories were used for analysis with three independent replicates. Trajectory analysis was conducted using GROMACS^2^ , and Python-based tools like MDAnalysis package (version 2.10.0)^3^ were also used for data processing and quantitative analysis. Results were reported as the mean ± standard error of the mean (SEM) across the three independent replicates. Molecular structures and simulation trajectories were visualized and inspected using Visual Molecular Dynamics^4^ (VMD, version 1.9.4) and PyMOL^5^ (version 0.99).

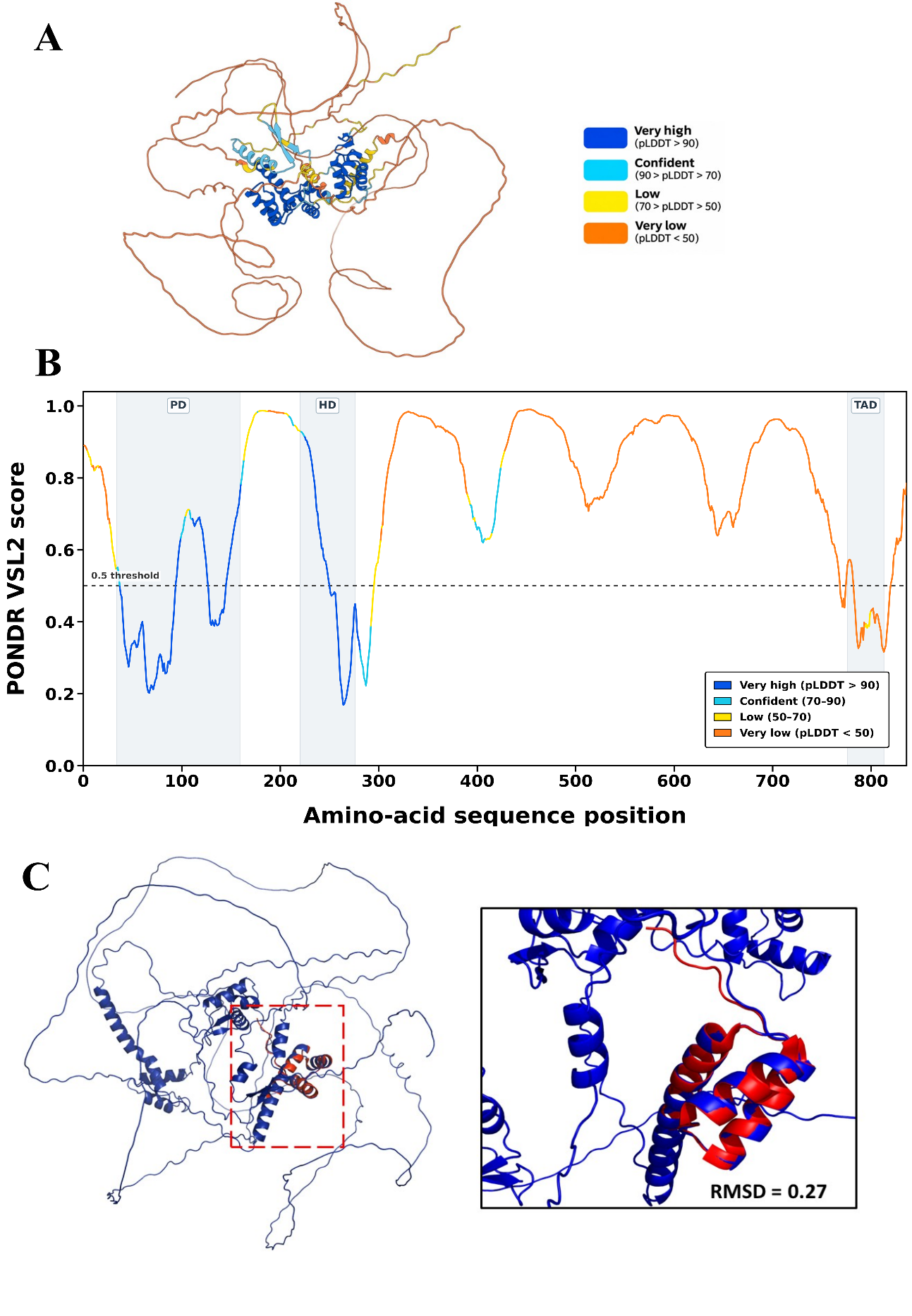

**Figure S1.** (A) AlphaFold-predicted structure of PAX3::FOXO1, coloured according to the predicted local distance difference test (pLDDT) scores, which indicate the confidence level of the predicted structural regions; (B) Prediction of the disorderness of the regions in PAX3::FOXO1 using PONDR; (C) Alignment of the AlphaFold predicted structure (in blue) with the experimentally resolved HD domain structure (PDB ID: 3CMY; in red).

**Table-1:** Summary of non-bonded interaction analysis.

| **Type of Interaction** | **System** | **Domain** | | **No of non-bonded interactions** | **Total (Intra- vs Inter-molecular)** | **Total no of non-bonded interactions** |
| --- | --- | --- | --- | --- | --- | --- |
| **H-Bonds** | PAX3::FOXO1 | DBD | | 154 ± 4 | 407 ± 5 | 407 ± 5 |
|  |  | LCD | | 200 ± 6 |  |  |
|  |  | Inter-domain (DBD-LCD) | | 55 ± 3 |  |  |
|  | PAX3::FOXO1-DNA | Intramolecular | DBD | 147 ± 2 | 384 ± 3 | 407 ± 3 |
|  |  |  | LCD | 189 ± 5 |  |  |
|  |  |  | Inter-domain  (DBD-LCD) | 49 ± 5 |  |  |
|  |  | Intermolecular | DBD | 13±1 | 23±2 |  |
|  |  |  | LCD | 10±2 |  |  |
| **Salt-bridge** | PAX3::FOXO1 | DBD | | 23 ± 2 | 51 ± 4 | 51 ± 4 |
|  |  | LCD | | 7 ± 1 |  |  |
|  |  | Inter-domain (DBD-LCD) | | 20 ± 3 |  |  |
|  | PAX3::FOXO1-DNA | Intramolecular | DBD | 20 ± 1 | 43 ± 2 | 50 ± 2 |
|  |  |  | LCD | 7 ± 0.5 |  |  |
|  |  |  | Inter-domain (DBD-LCD) | 15 ± 2 |  |  |
|  |  | Intermolecular | DBD | 6 ± 0.1 | 7 ± 0.2 |  |
|  |  |  | LCD | 1 ± 0.3 |  |  |
| **Cation–π** | PAX3::FOXO1 | DBD | | 17 ± 0.5 | 35 ± 1 | 35 ± 1 |
|  |  | LCD | | 13 ± 0.8 |  |  |
|  |  | Inter-domain (DBD-LCD) | | 5 ± 0.7 |  |  |
|  | PAX3::FOXO1-DNA | Intramolecular | DBD | 16 ± 0.1 | 29 ± 0.5 | 39±1.5 |
|  |  |  | LCD | 11 ± 0.8 |  |  |
|  |  |  | Inter-domain (DBD-LCD) | 2 ± 0.4 |  |  |
|  |  | Intermolecular | DBD | 7 ± 0.4 | 10±1 |  |
|  |  |  | LCD | 3 ± 0.4 |  |  |

**Table S2.** Secondary structure analysis**.**

|  | **Secondary Structure** | **PAX3::FOXO1**  **(%)** | **PAX3::FOXO1-DNA (%)** |
| --- | --- | --- | --- |
| Full-length | α-helix | 25.6 ± 0.25 | 24.6 ± 0.6 |
|  | β-sheet | 4.0 ± 0.3 | 4.4 ± 0.3 |
|  | Random coil | 70.0 ± 0.2 | 71.0 ± 0.6 |
| DBD | α-helix | 50.1 ± 0.2 | 50.0 ± 0.3 |
|  | β-sheet | 1.2 ± 0.4 | 3.2 ± 0.7 |
|  | Random coil | 48.3 ± 0.5 | 47.0 ± 0.5 |
| LCD | α-helix | 13.5 ± 0.4 | 12.0 ± 0.8 |
|  | β-sheet | 5.4 ± 0.36 | 5.0 ± 0.3 |
|  | Random coil | 81.5 ± 0.04 | 83.2 ± 0.6 |

**Table S3.** Top 10 High-Occupancy Cation–π Interactions (Residue-Residue).

| **Sl. No.** | **System** | **Cation–π interactions** | **Occupancy (%)** |
| --- | --- | --- | --- |
| 1 | PAX3::FOXO1 | ARG495 – PHE494 | 100.0 |
| 2 |  | LYS161 – PHE162 | 100.0 |
| 3 |  | ARG406 – TRP418 | 100.0 |
| 4 |  | LYS443 – PHE444 | 100.0 |
| 5 |  | ARG270 – TRP266 | 100.0 |
| 6 |  | LYS122 – TYR121 | 100.0 |
| 7 |  | ARG275 – TRP274 | 99.996 |
| 8 |  | ARG74 – TYR20 | 99.984 |
| 9 |  | ARG270 – PHE267 | 99.980 |
| 10 |  | LYS403 – PHE404 | 100.0 |
| 1 | PAX3::FOXO1-DNA | ARG495 – PHE494 | 100.0 |
| 2 |  | ARG275 – TRP274 | 100.0 |
| 3 |  | ARG270 – PHE238 | 100.0 |
| 4 |  | LYS117 – TYR121 | 100.0 |
| 5 |  | LYS122 – TYR121 | 100.0 |
| 6 |  | ARG271 – TYR243 | 100.0 |
| 7 |  | ARG223 – DA5 | 100.0 |
| 8 |  | LYS161 – PHE162 | 100.0 |
| 9 |  | LYS403 – PHE404 | 100.0 |
| 10 |  | ARG270 – TRP266 | 100.0 |

**Table S4.** Top 10 High-Occupancy Salt Bridges (Residue–Residue).

| **Sl. No.** | **System** | **Salt bridge** | **Occupancy (%)** |
| --- | --- | --- | --- |
| 1 | PAX3::FOXO1 | ARG735–GLU132 | 100.000 |
| 2 |  | ARG406–GLU410 | 100.000 |
| 3 |  | ARG220–ASP794 | 99.999 |
| 4 |  | ARG800–ASP810 | 99.928 |
| 5 |  | ARG159–GLU167 | 99.893 |
| 6 |  | ARG262–ASP656 | 99.863 |
| 7 |  | ARG221–GLU796 | 99.691 |
| 8 |  | ARG249–GLU260 | 99.683 |
| 9 |  | ARG450–ASP467 | 99.652 |
| 10 |  | ARG270–GLU235 | 99.645 |
| 1 | PAX3::FOXO1-DNA | ARG448–ASP810 | 100.000 |
| 2 |  | ARG89–ASP794 | 99.993 |
| 3 |  | ARG249–GLU260 | 99.982 |
| 4 |  | ARG270–GLU235 | 99.950 |
| 5 |  | ARG800–ASP814 | 99.917 |
| 6 |  | GLU166–LYS122 | 99.760 |
| 7 |  | GLU61–LYS58 | 99.436 |
| 8 |  | GLU120–LYS117 | 99.394 |
| 9 |  | ARG735–GLU169 | 98.632 |
| 10 |  | ARG236–GLU232 | 98.632 |

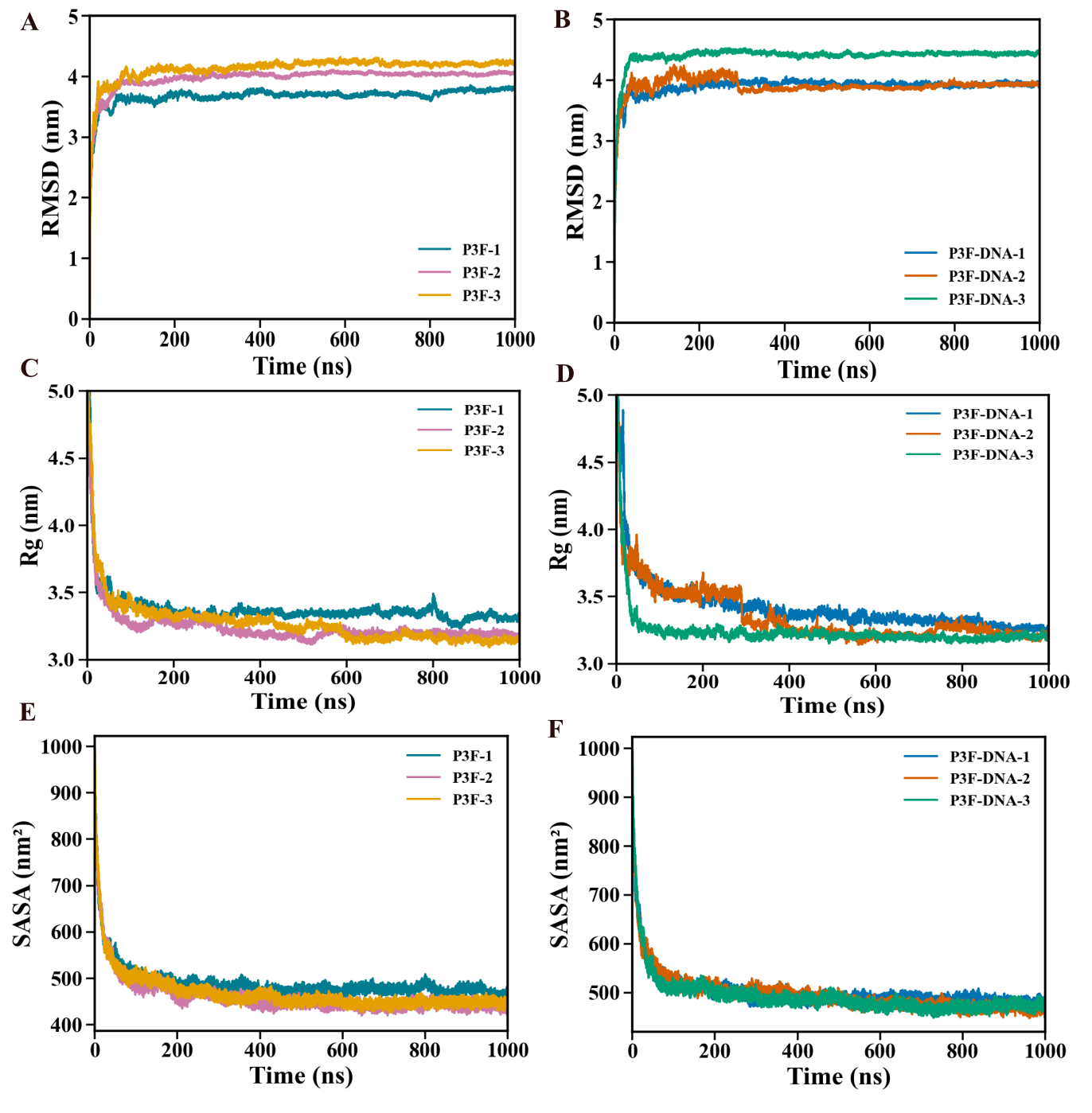

**Figure S2. Comparative analysis of the structural properties of PAX3::FOXO1 and PAX3::FOXO1-DNA across three independent MD simulation replicates.** Time evolution of root-mean-square deviation (A, B), radius of gyration (C, D), and solvent-accessible surface area (E, F), for PAX3::FOXO1 and PAX3::FOXO1-DNA, respectively.

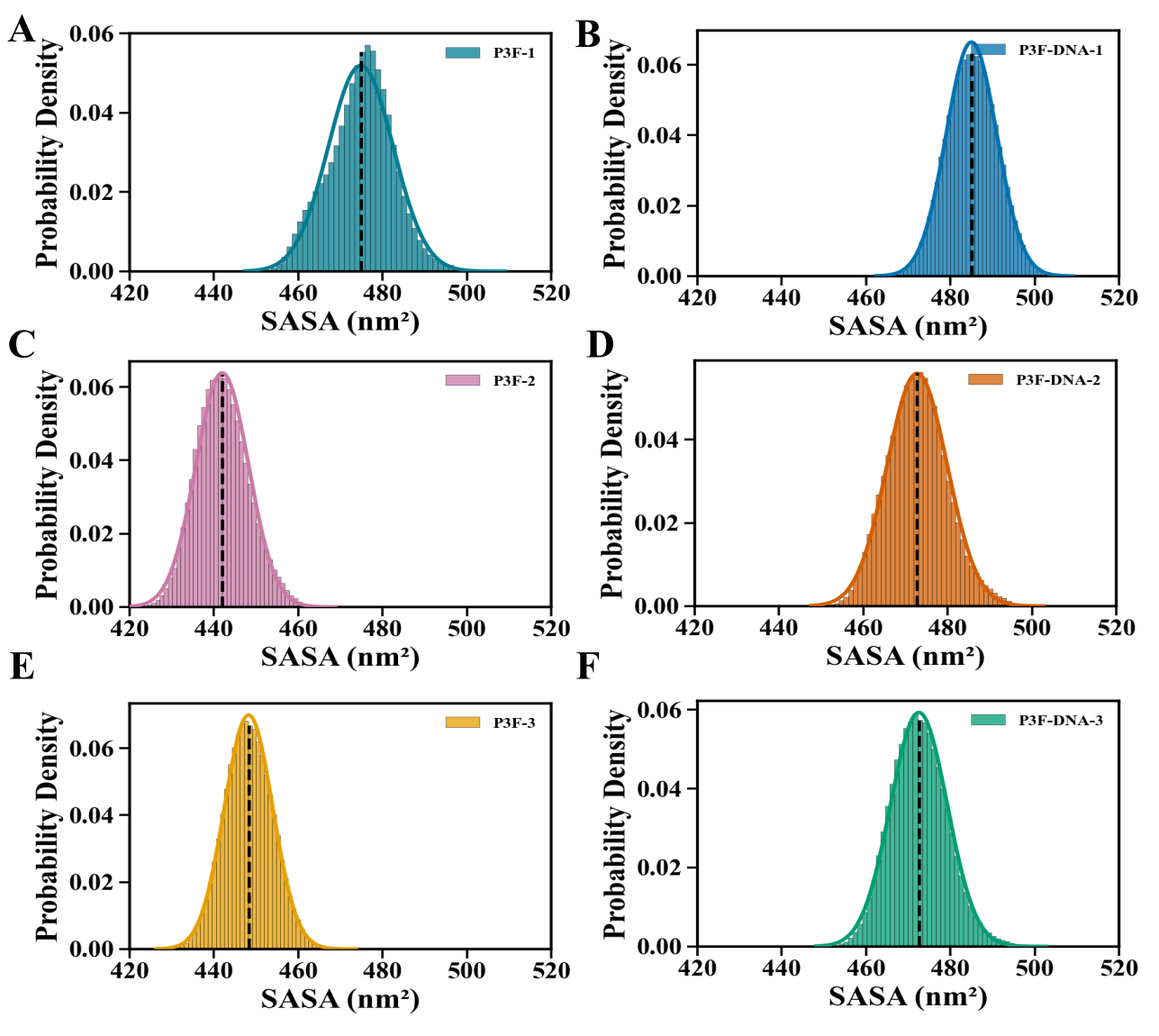

**Figure S3. Probability density distributions of solvent-accessible surface area (SASA) for PAX3::FOXO1 and the PAX3::FOXO1–DNA across three independent 1-µs MD simulation replicates.** SASA distributions for the three independent replicates of PAX3::FOXO1 (A, C, E) and the PAX3::FOXO1–DNA complex (B, D, F). The distributions were derived from the 500–1,000 ns segments of the respective trajectories. Histograms represent the probability densities, and solid curves indicate the corresponding Gaussian fits. Vertical dashed lines mark the mean SASA values for each replicate.

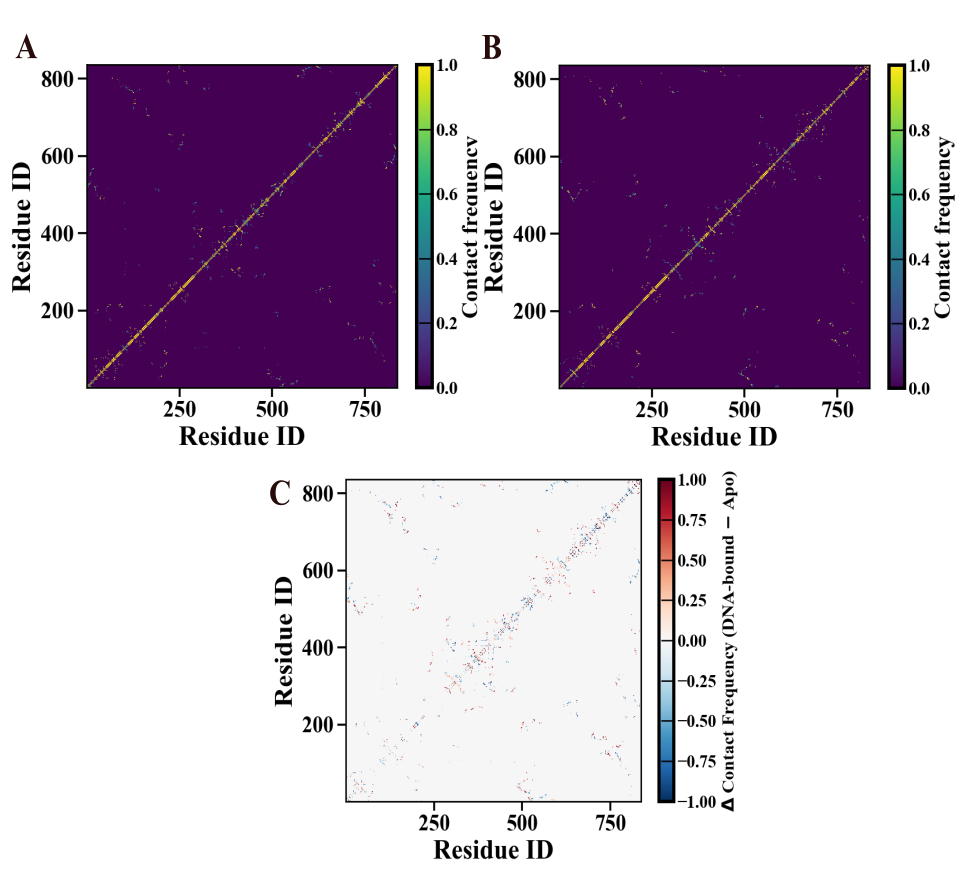

**Figure S4.** **Comparative residue–residue contact frequency maps of PAX3::FOXO1 and PAX3::FOXO1-DNA.** (A, B) Residue–residue contact frequency map of PAX3:: in the and PAX3::FOXO1-DNA, respectively. The color scale represents contact frequency, ranging from 0 (purple; no contact) to 1 (yellow; contact observed throughout the analysed trajectory. (C) Difference contact map showing the change in contact frequency upon DNA binding.

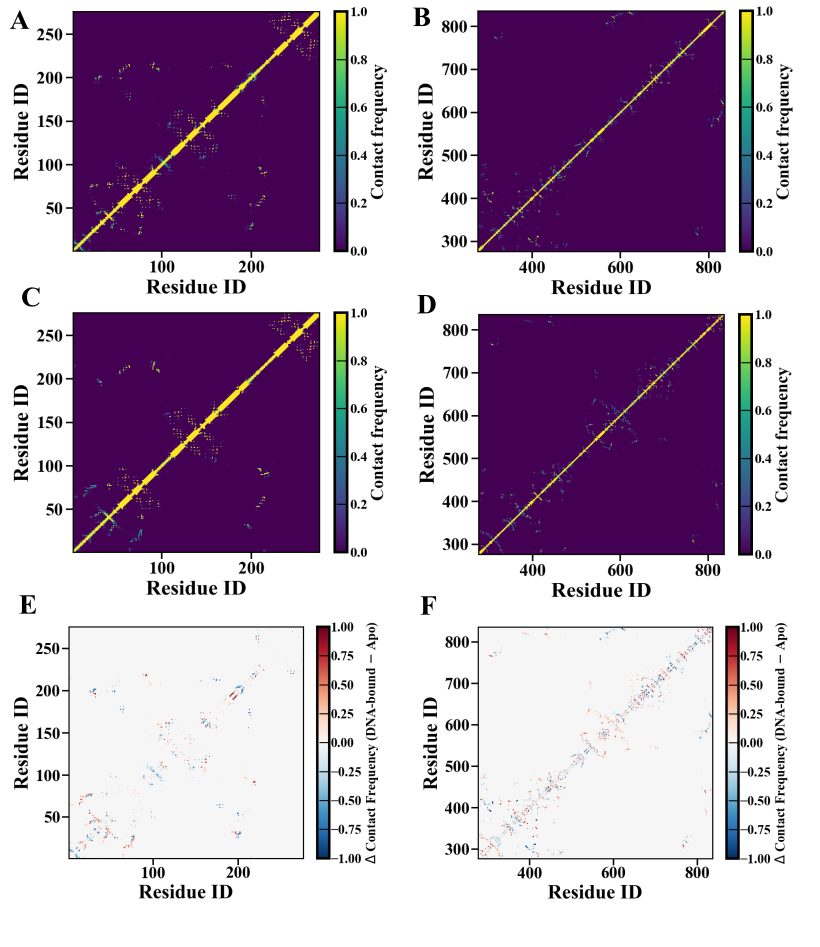

**Figure S5. Residue–residue contact maps of P3F in the apo and DNA-bound states**. Residue–residue contact frequency maps of PAX3::FOXO1 showing the DBD (A) and LCD (B), and the PAX3::FOXO1–DNA showing the DBD (C) and LCD (D). Contact frequencies are represented by the colour scale. Difference contact maps between the apo and DNA-bound states are shown for the DBD (E) and LCD (F).

**Figure S6.** **Protein–DNA contact maps in the DBD.** Protein–DNA contact map for Set 2 (A) and Set 3 (B) , respectively. The y-axis lists the interacting protein residues of DBD, while the x-axis denotes the DNA bases involved in the contacts. The colour scale represents the minimum heavy-atom distance (Å) between each protein residue and DNA base. Only protein residues exhibiting detectable contacts with DNA are shown.

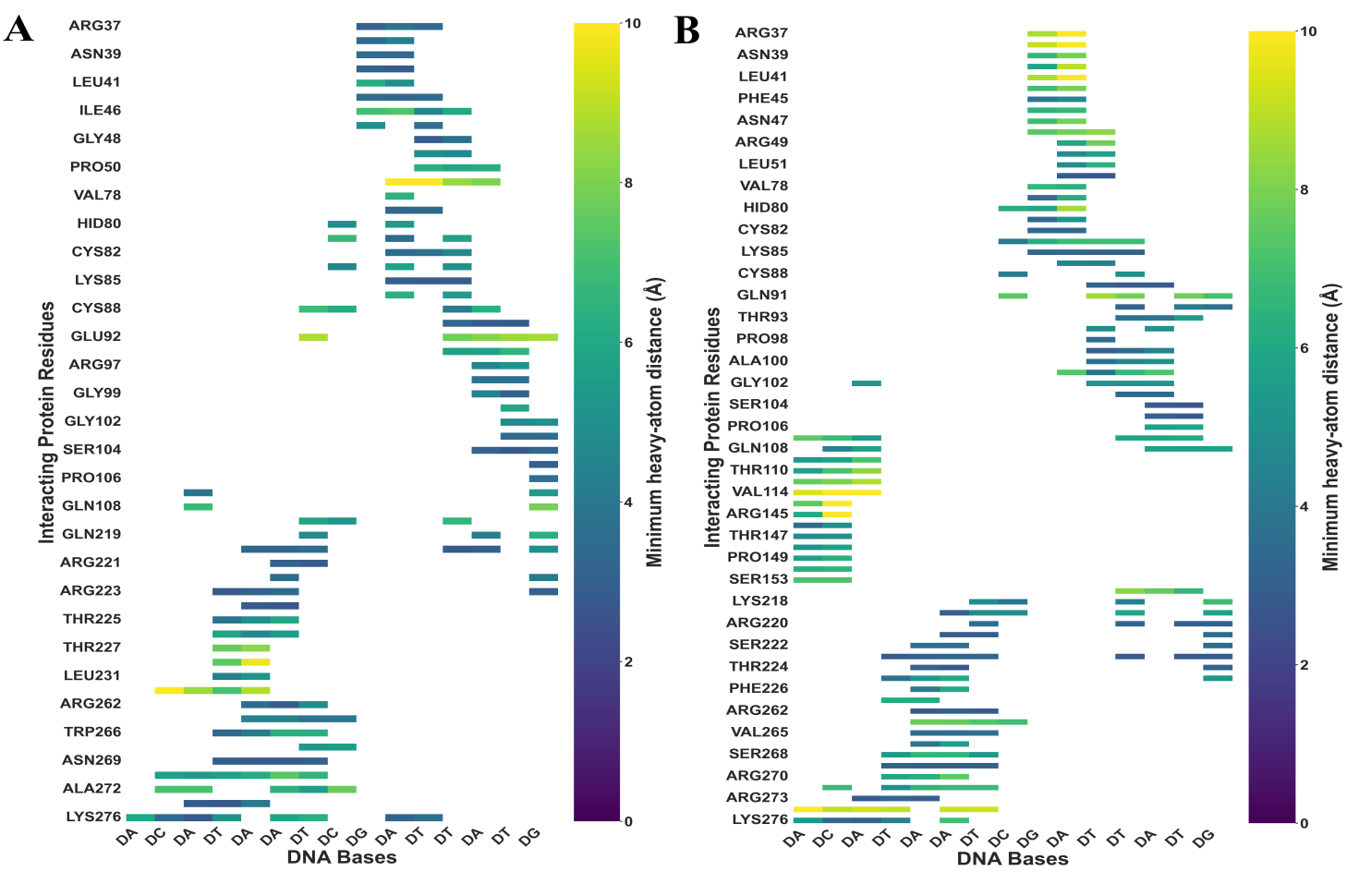

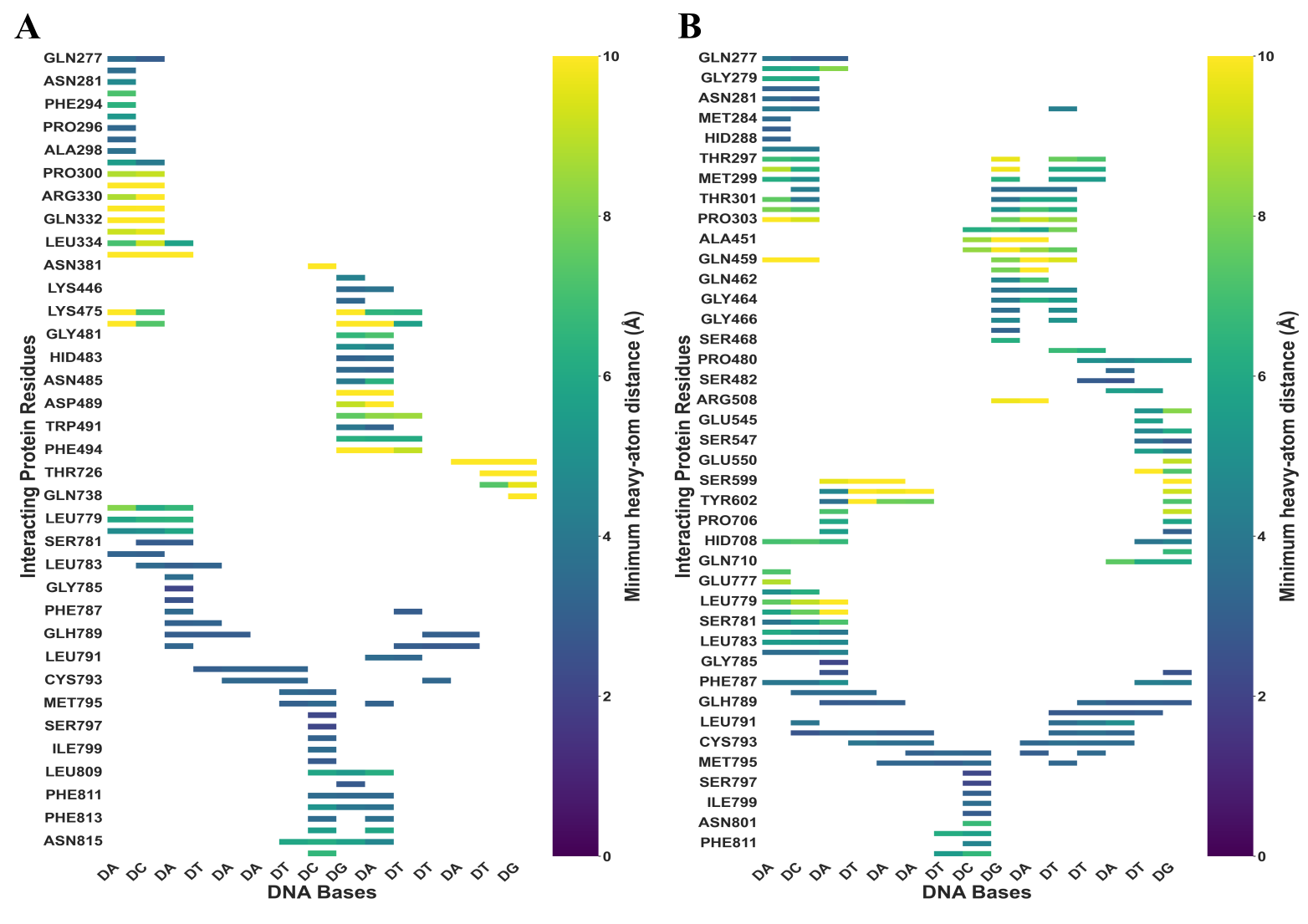

**Figure S7.** **Protein–DNA contact maps in the LCD.** Protein–DNA contact map for Set 2 (A) and Set 3 (B) , respectively. The y-axis lists the interacting protein residues of LCD, while the x-axis denotes the DNA bases involved in the contacts. The colour scale represents the minimum heavy-atom distance (Å) between each protein residue and DNA base. Only protein residues exhibiting detectable contacts with DNA are shown.

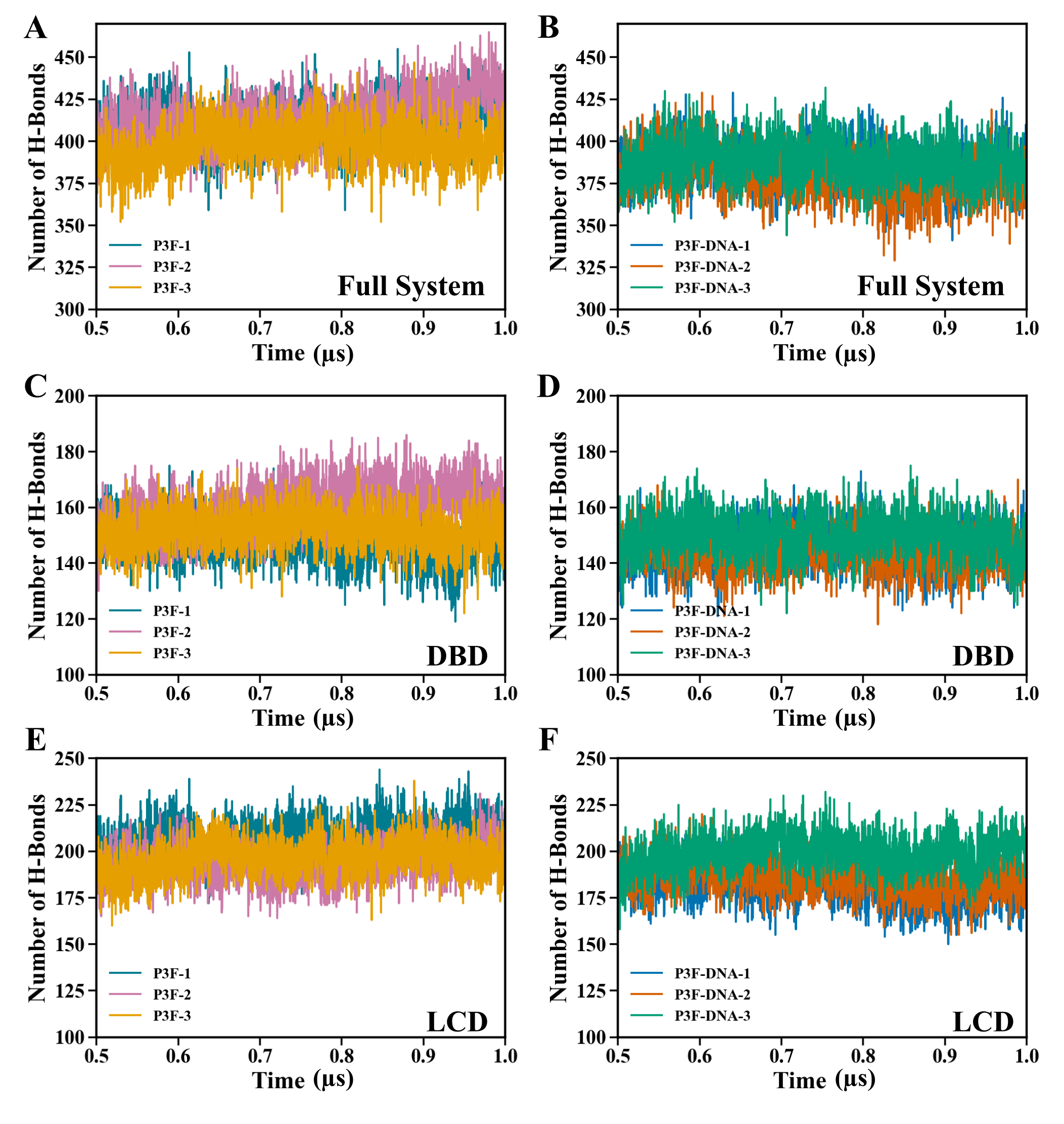

**Figure S8. Comparative analysis of hydrogen-bond formation in PAX3::FOXO1 and the PAX3::FOXO1–DNA across three independent MD simulation replicates during 500–1000 ns.** Time evolution of the total number of hydrogen bonds in the full-length PAX3::FOXO1 (A), PAX3::FOXO1-DNA (B), DBD of PAX3::FOXO1 (C), DBD of PAX3::FOXO1-DNA (D), and LCD of PAX3::FOXO1 (E), and LCD of PAX3::FOXO1-DNA (F). P3F-1, P3F-2, and P3F-3 denote the three independent PAX3::FOXO1 replicates, whereas P3F-DNA-1, P3F-DNA-2, and P3F-DNA-3 denote the corresponding PAX3::FOXO1–DNA replicates.

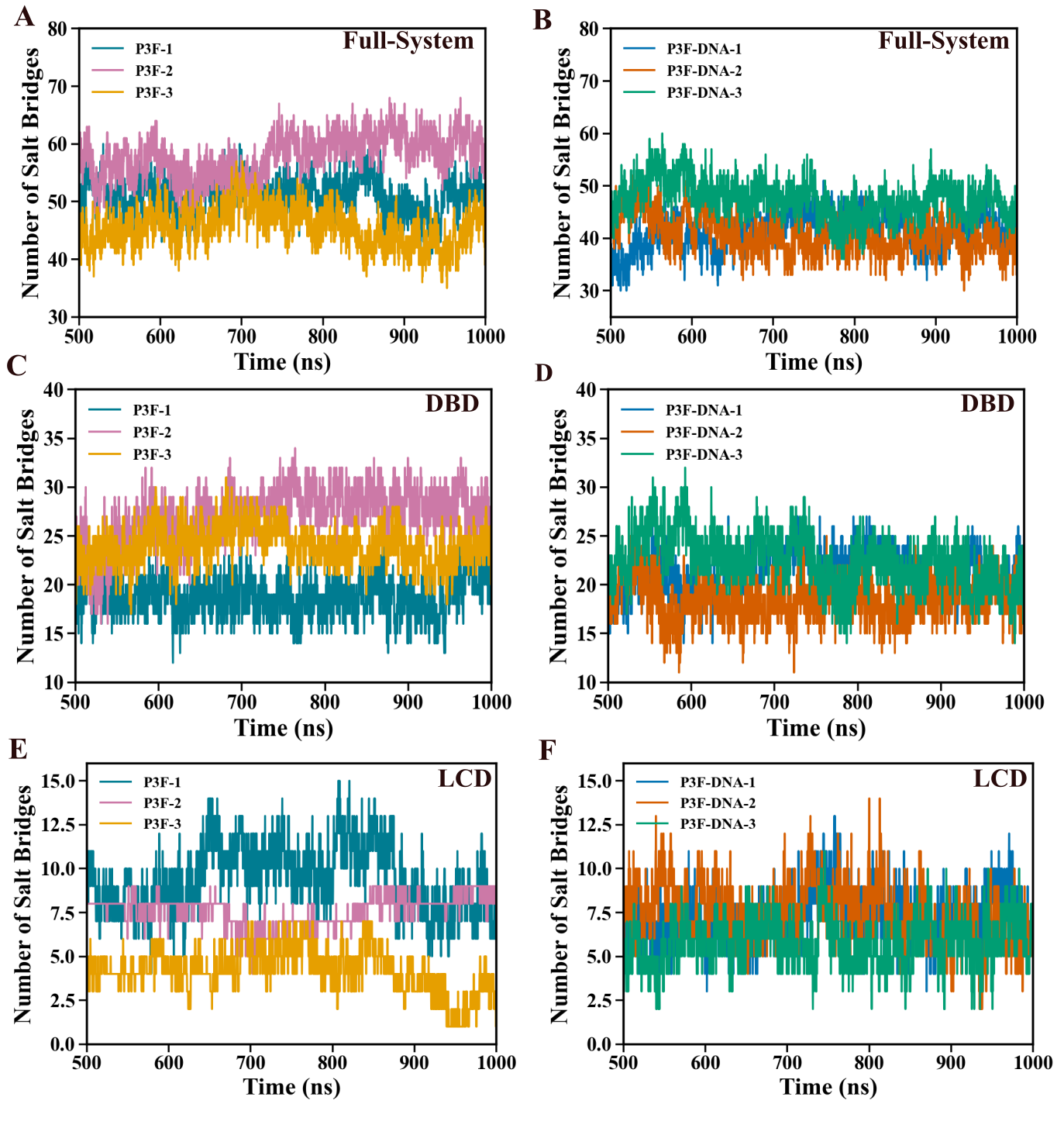

**Figure S9.** **Comparative analysis of salt-bridge interactions in protein-only PAX3::FOXO1 (P3F) and P3F–DNA complexes across three independent MD simulation replicates during 500–1000 ns.** Time evolution of the total number of salt-bridges in the full-length PAX3::FOXO1 (A), PAX3::FOXO1-DNA (B), DBD of PAX3::FOXO1 (C), DBD of PAX3::FOXO1-DNA (D), and LCD of PAX3::FOXO1 (E), and LCD of PAX3::FOXO1-DNA (F). P3F-1, P3F-2, and P3F-3 denote three independent replicates of PAX3::FOXO1, whereas P3F-DNA-1, P3F-DNA-2, and P3F-DNA-3 denote the corresponding PAX3::FOXO1–DNA replicates.

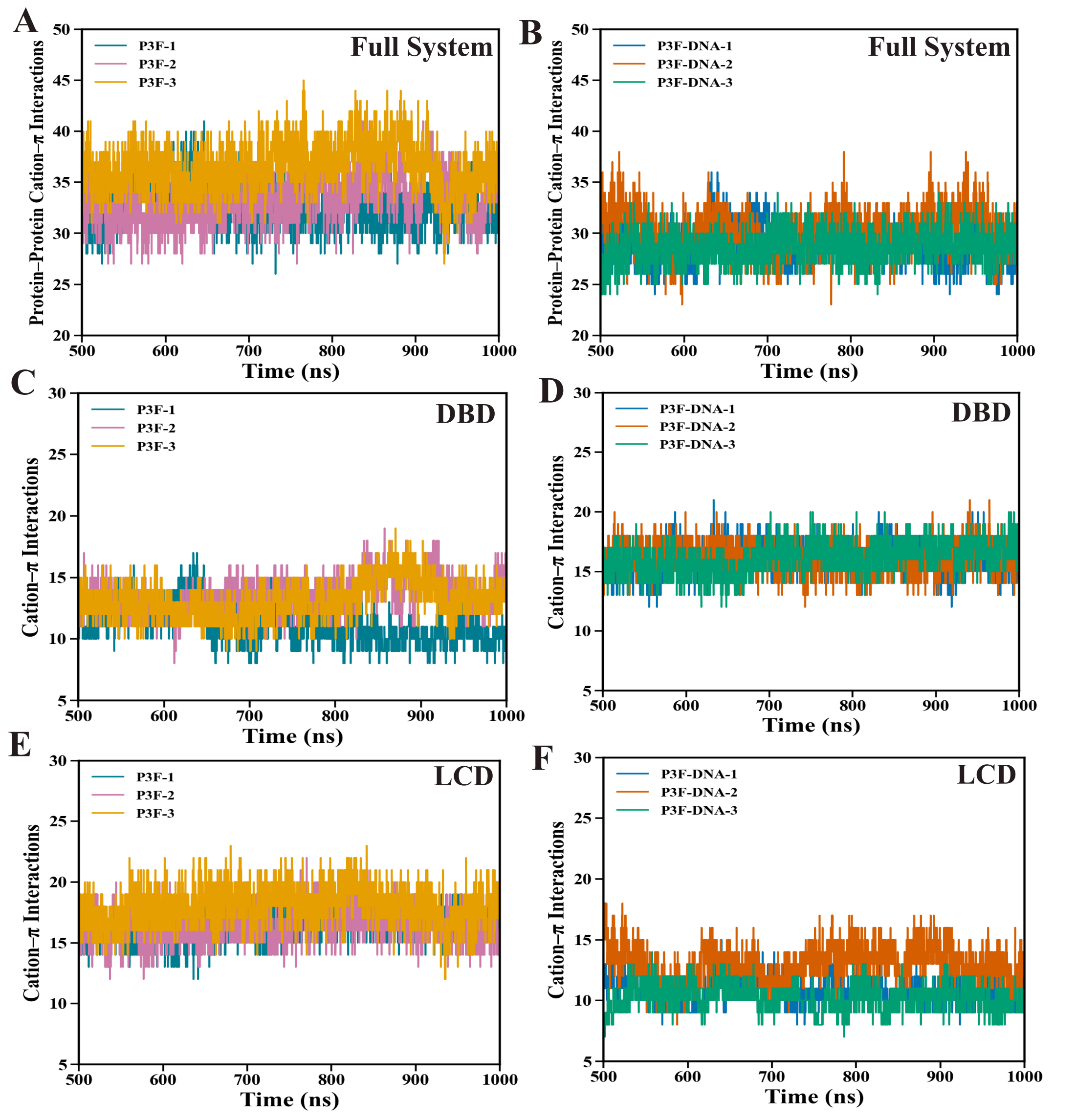

**Figure 10.** **Time evolution of protein–protein cation–π interactions in PAX3::FOXO1 and PAX3::FOXO1–DNA systems.** Time evolution of the total number of cation–π interactions in the full-length PAX3::FOXO1 (A), PAX3::FOXO1-DNA (B), DBD of PAX3::FOXO1 (C), DBD of PAX3::FOXO1-DNA (D), and LCD of PAX3::FOXO1 (E), and LCD of PAX3::FOXO1-DNA (F). P3F-1, P3F-2, and P3F-3 denote three independent replicates of PAX3::FOXO1, whereas P3F-DNA-1, P3F-DNA-2, and P3F-DNA-3 denote the corresponding PAX3::FOXO1–DNA replicates.

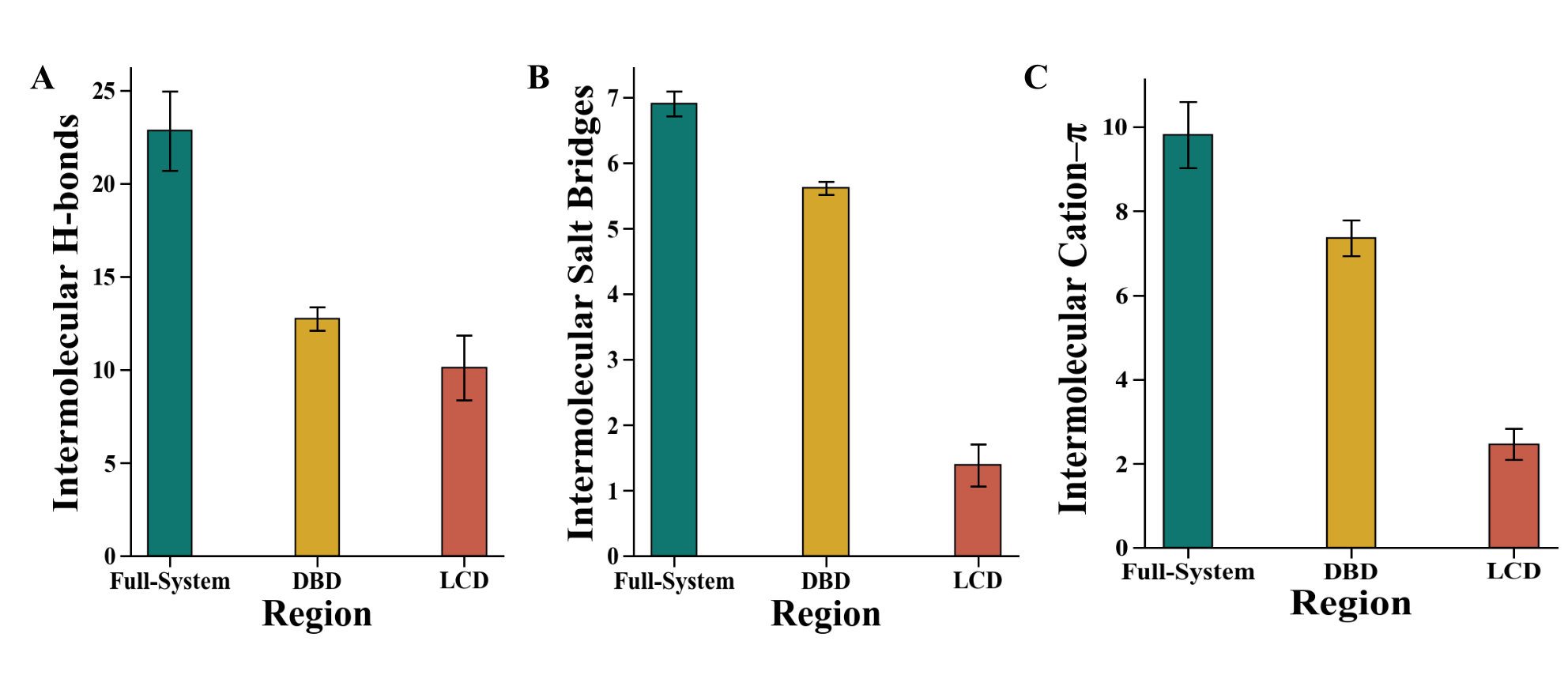

**Figure S11. Regional distribution of intermolecular interactions.** (A) Number of intermolecular hydrogen bonds, (B) intermolecular salt bridges, and (C) intermolecular cation–π interactions calculated for the PAX3::FOXO1, DNA-binding domain (DBD), and low complexity domain (LCD). Bars represent the mean of the number of interaction, and error bars indicate the standard error of the mean (SEM) across three independent molecular dynamics simulation replicates.

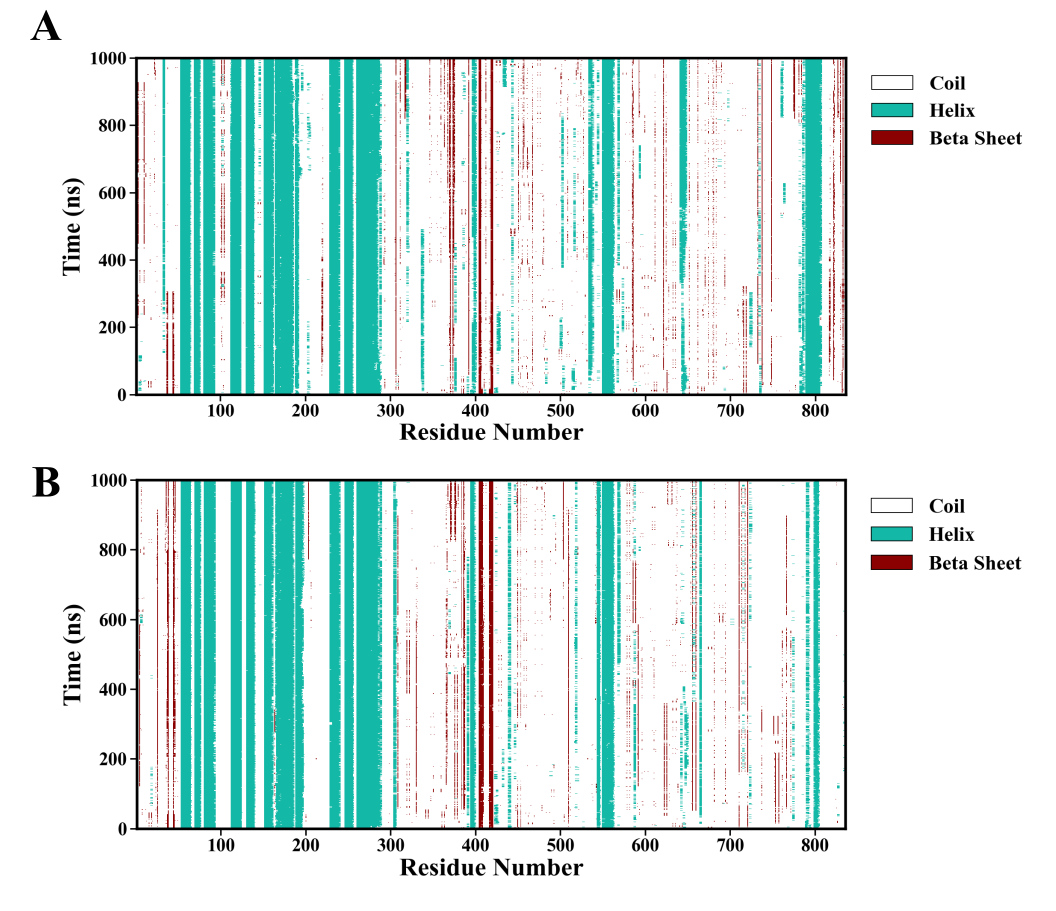

**Figure S12.** **Evolution of secondary structure with time for replicate-2.** Time-resolved DSSP secondary structure maps of 1-µs MD simulations for PAX3::FOXO1(A) and PAX3::FOXO1-DNA (B). Secondary structural elements are color-coded as α-helix (cyan), β-sheet (red), and coil (white).

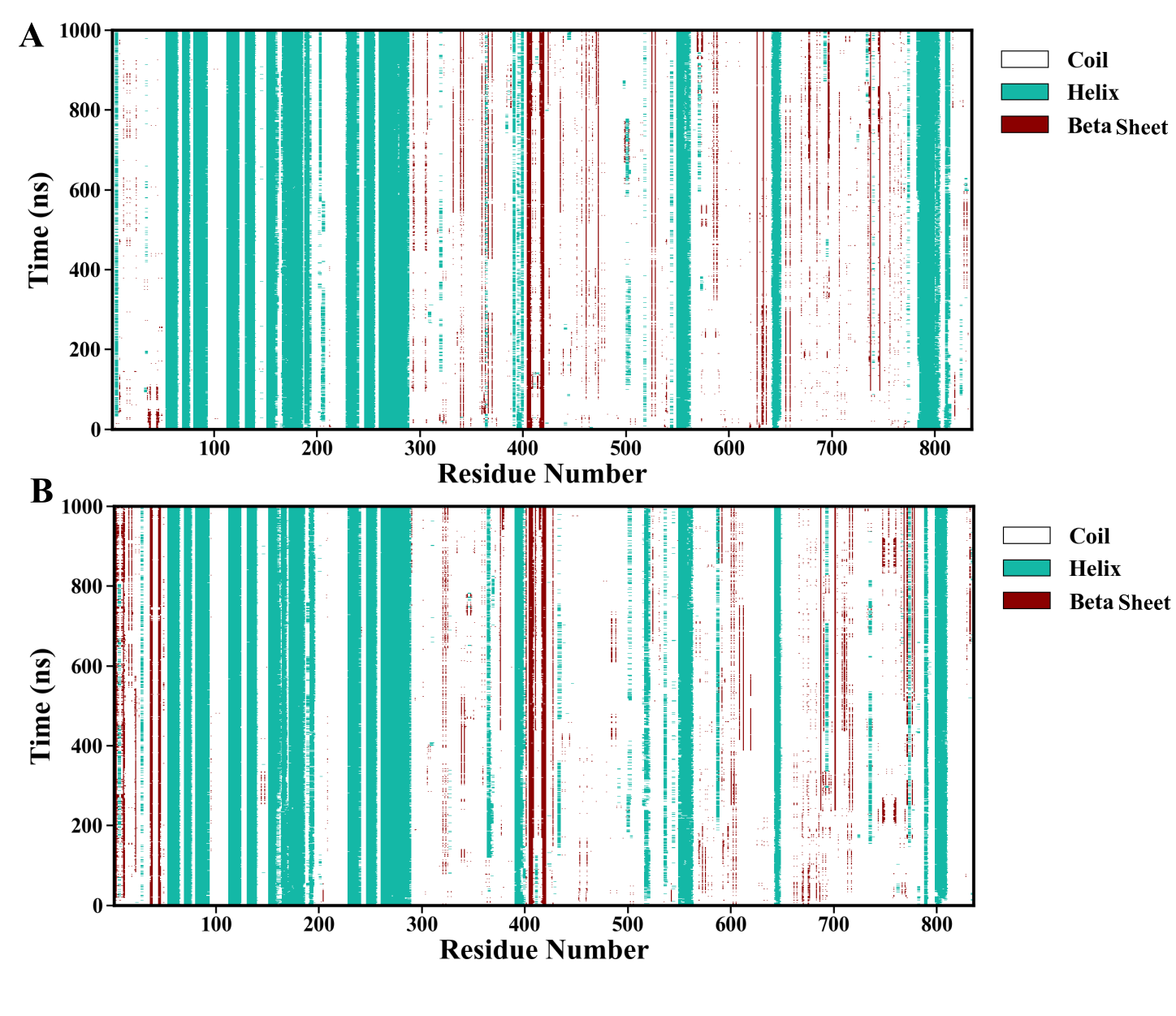

**Figure S13.** **Evolution of secondary structure with time for replicate-3.** A, B denote time-resolved DSSP secondary structure maps of 1-µs MD simulations for PAX3::FOXO1 and PAX3::FOXO1-DNA respectively. Secondary structural elements are color-coded as α-helix (cyan), β-sheet (red), and coil (white).

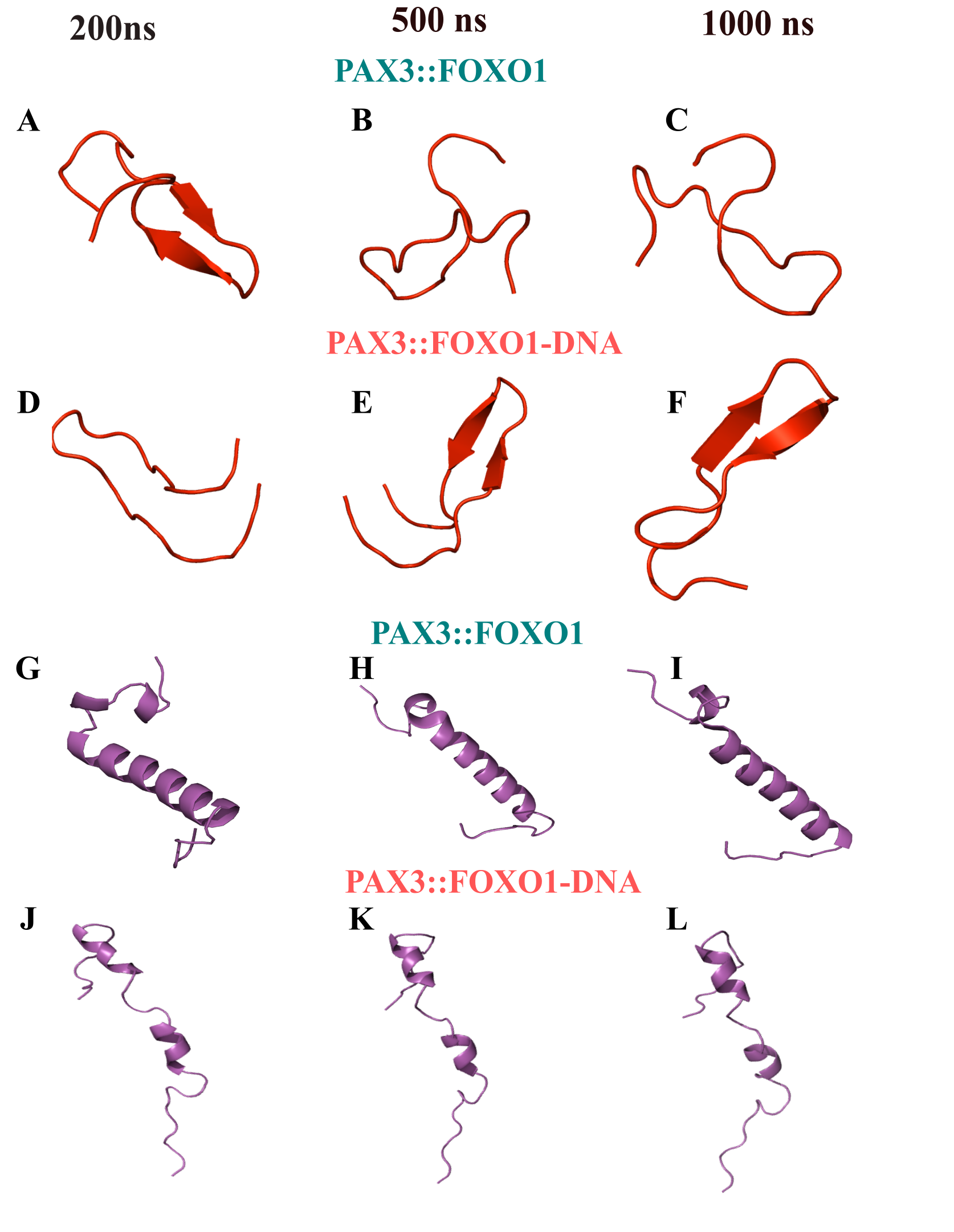

**Figure S14.** **Representative conformational snapshots of PAX3::FOXO1 and PAX3::FOXO1–DNA at different stages of the MD simulations.** A, B and C are the representative conformations of PAX3::FOXO1 at 200 ns, 500 ns, and 1 µs, respectively. D, E, and F are the corresponding conformations of PAX3::FOXO1 –DNA at 200 ns, 500 ns, and 1 µs, respectively. β-sheet regions (residues 37–45) highlighted in red. G,H and I are the representative conformations of PAX3::FOXO1 at 200 ns, 500 ns, and 1 µs, respectively. J, K and L are the corresponding conformations of P3F–DNA at 200 ns, 500 ns, and 1 µs, respectively. Helical regions (residues 788–797) highlighted in magenta.

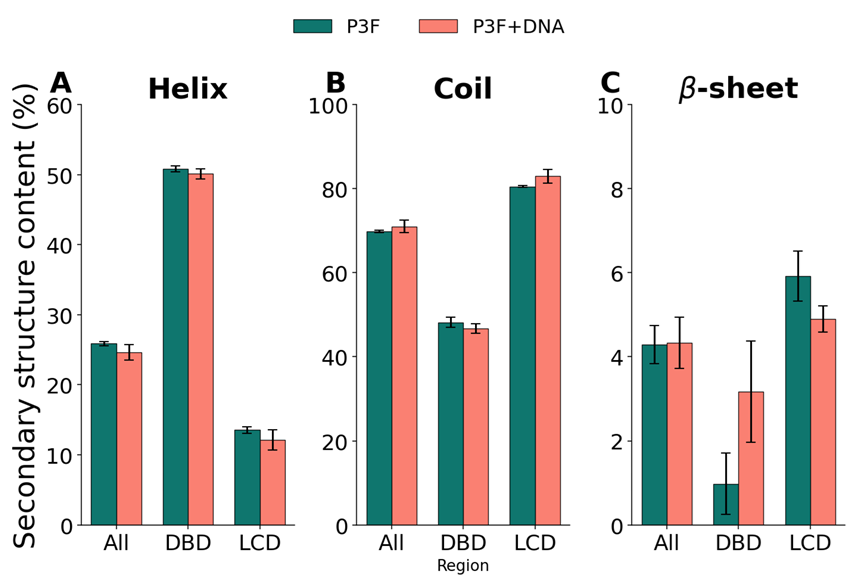

**Figure S15**. **DNA-induced changes in the secondary-structure composition of PAX3:FOXO1 (P3F).** Comparison of secondary-structure content (%) between apo PAX3::FOXO1 and PAX3::FOXO1-DNA across the whole protein, DNA-binding domain (DBD), and low-complexity domain (LCD). (A) α-Helix, (B) coil, and (C) β-sheet content.

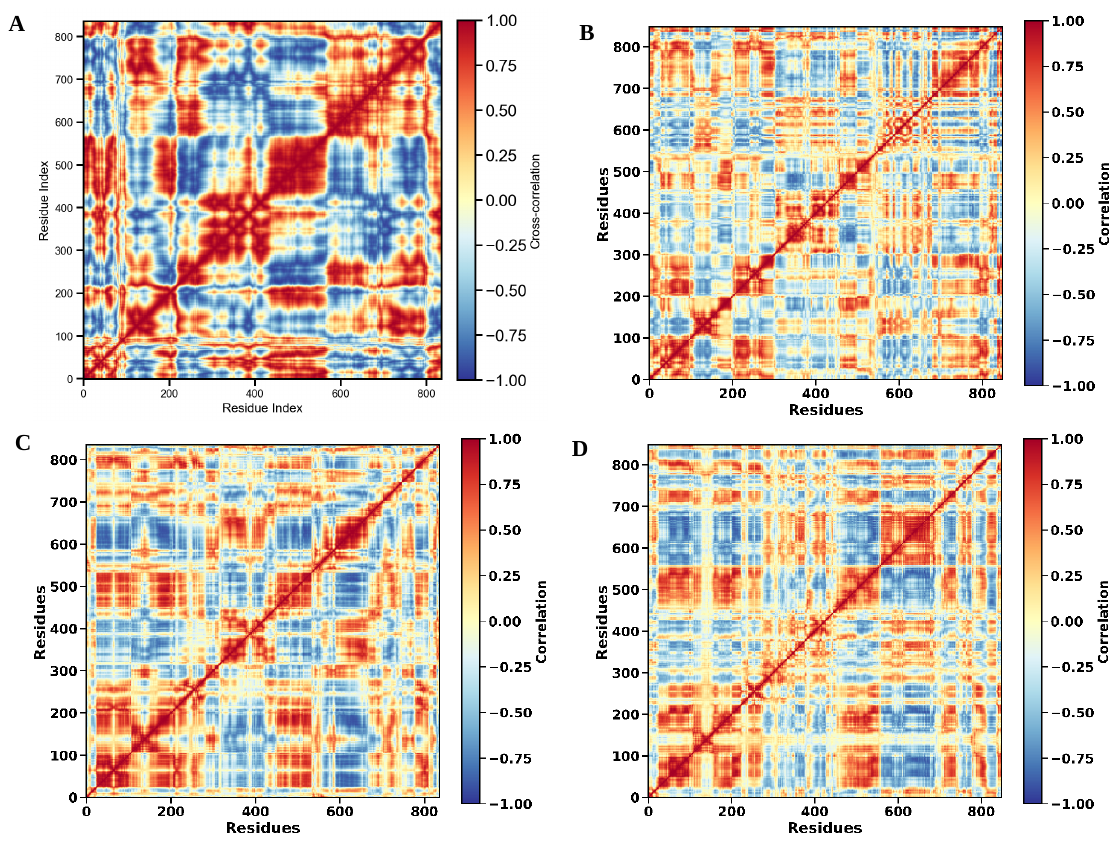

**Figure S16**. **Dynamic cross-correlation maps (DCCMs) of PAX3::FOXO1 in the absence and presence of DNA.** A and B show the apo PAX3::FOXO1 and PAX3::FOXO1-DNA from simulation sets 2, respectively. Whereas C and D show the corresponding PAX3::FOXO1 and PAX3::FOXO1–DNA respectively from sets 3. Residue indices are plotted along both axes. The colour scale represents the cross-correlation coefficient, ranging from −1 (blue, anticorrelated motions) to +1 (red, positively correlated motions), with values near 0 (white) indicating weak or no correlation between residue motions**.**

**A**

**B**

**D**

**C**

**Correlation**

**Residues**

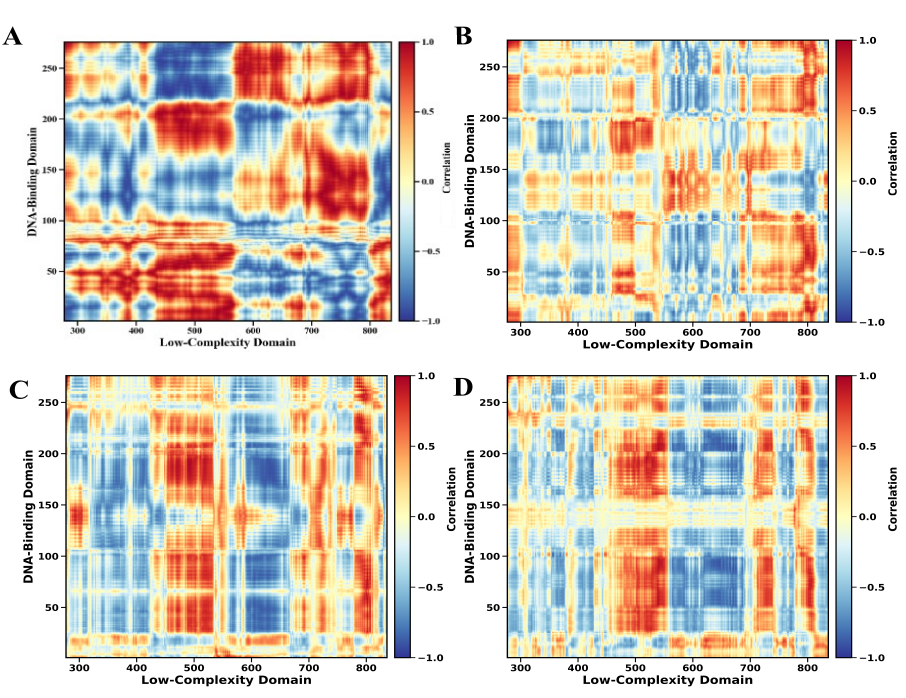

**Figure S17. Interdomain dynamic cross-correlation matrices (DCCMs) of PAX3::FOXO1 in the absence and presence of DNA.** DCCMs were calculated to characterize correlated motions between the DNA-binding domain (DBD) and low-complexity domain (LCD) of PAX3::FOXO1. A and B show the interdomain correlations between the apo PAX3::FOXO1 and its DNA bound state from simulation set-2, respectively, whereas panels C and D show the corresponding interdomain correlations in the PAX3::FOXO1 and PAX3::FOXO1–DNA for set-3. Residue indices of the DBD and LCD are plotted along the two axes. The colour scale represents the cross-correlation coefficient, ranging from −1 (blue, anticorrelated motions) to +1 (red, positively correlated motions), with values near 0 (white) indicating weak or no correlated motion between the two domains.

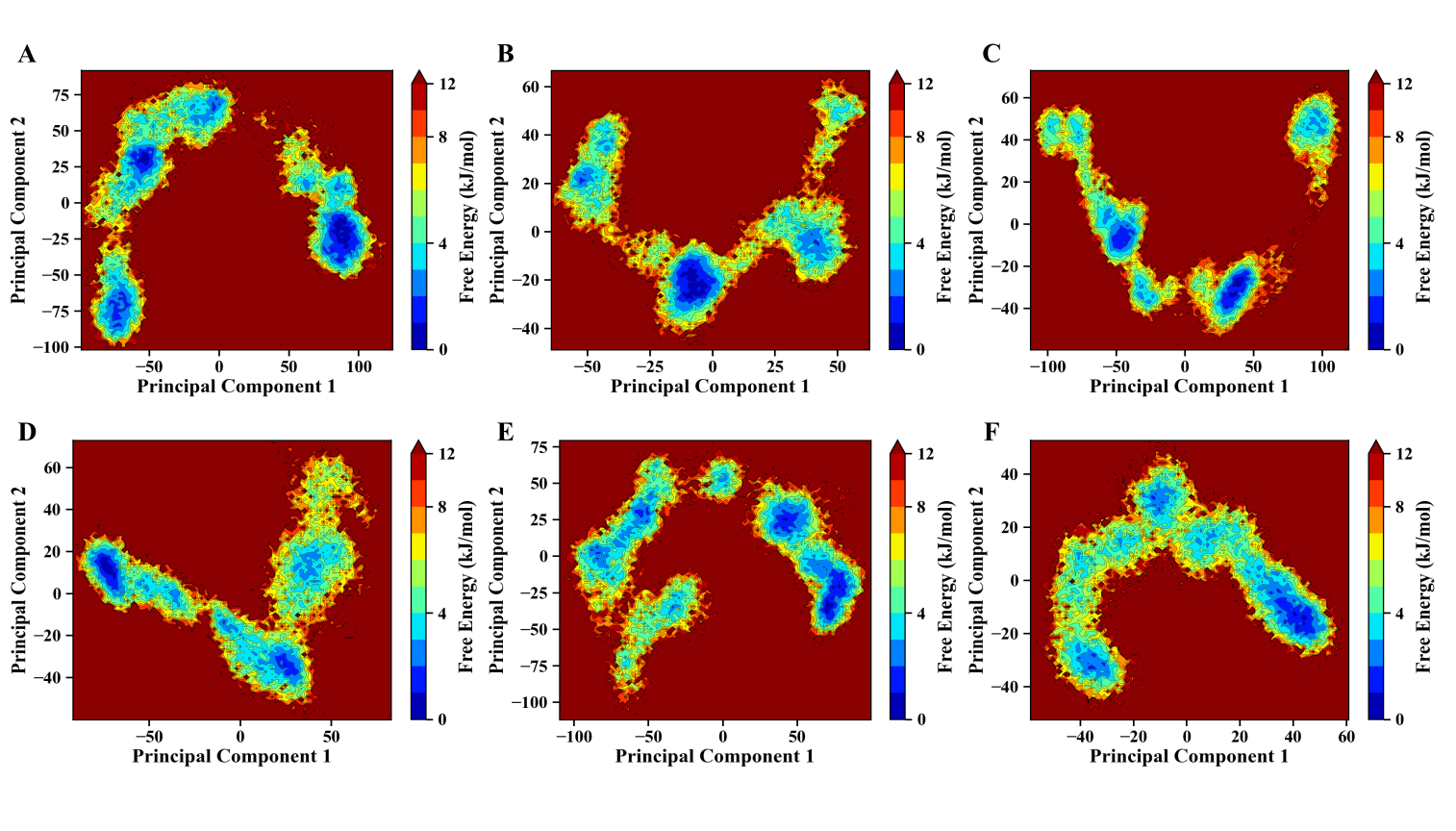

**Figure S18.** **Principal component analysis (PCA)-based free-energy landscapes (FELs)** of PAX3::FOXO1 in the apo (A-B-C) and DNA-bound states (D-E-F). FEL of PAX3::FOXO1. The colour scale represents the relative free energy, with dark blue corresponding to the lowest-energy regions and progressively warmer colours indicating higher free-energy regions.

**3. REFERENCES.**

(1)	Jumper, J.; Evans, R.; Pritzel, A.; Green, T.; Figurnov, M.; Ronneberger, O.; Tunyasuvunakool, K.; Bates, R.; Žídek, A.; Potapenko, A.; Bridgland, A.; Meyer, C.; Kohl, S. A. A.; Ballard, A. J.; Cowie, A.; Romera-Paredes, B.; Nikolov, S.; Jain, R.; Adler, J.; Back, T.; Petersen, S.; Reiman, D.; Clancy, E.; Zielinski, M.; Steinegger, M.; Pacholska, M.; Berghammer, T.; Bodenstein, S.; Silver, D.; Vinyals, O.; Senior, A. W.; Kavukcuoglu, K.; Kohli, P.; Hassabis, D. Highly Accurate Protein Structure Prediction with AlphaFold. *Nature* **2021**, *596* (7873), 583–589. https://doi.org/10.1038/s41586-021-03819-2

(2)	Abraham, M. J.; Murtola, T.; Schulz, R.; Páll, S.; Smith, J. C.; Hess, B.; Lindahl, E. GROMACS: High Performance Molecular Simulations through Multi-Level Parallelism from Laptops to Supercomputers. *SoftwareX* **2015**, *1–2*, 19–25. https://doi.org/10.1016/j.softx.2015.06.001

(3)	Michaud‐Agrawal, N.; Denning, E. J.; Woolf, T. B.; Beckstein, O. MDAnalysis: A Toolkit for the Analysis of Molecular Dynamics Simulations. *J. Comput. Chem.* **2011**, *32* (10), 2319–2327. https://doi.org/10.1002/jcc.21787

(4)	Fernandes, H. S.; Sousa, S. F.; Cerqueira, N. M. F. S. A. VMD Store–A VMD Plugin to Browse, Discover, and Install VMD Extensions. *J. Chem. Inf. Model.* **2019**, *59* (11), 4519–4523. https://doi.org/10.1021/acs.jcim.9b00739

(5)	Schrödinger, L. The PyMOL Molecular Graphics System. The PyMOL Molecular Graphics System 2024.
